# Spatially-resolved multimodal profiling of entorhinal cortex layer IIa neurons in health and early amyloidosis

**DOI:** 10.64898/2026.12.11.772890

**Authors:** Ana Morello Megias, Bhanu Shankar Dhulipalla, Jerald Shin, Zachery Standen, Devika Aggarwal, Afzalbek Fayzullaev, Michael E. Hasselmo, Chao Zhang, Jennifer I. Luebke, Jean-Pierre Roussarie

## Abstract

The entorhinal cortex (EC) is essential for episodic memory formation and a pathological hotspot in Alzheimer’s disease (AD). During preclinical stages of AD, while amyloid plaques accumulate throughout the cortex, a subset of neurons from layer IIa of entorhinal cortex (ECIIa) are the first to undergo neurofibrillary tangle (NFT) formation and neurodegeneration. ECIIa neurons are heterogeneous at the molecular, morphological and electrophysiological levels, but how this heterogeneity is organized anatomically, how it relates to gene expression, and how amyloid-β (Aβ) perturbs it, remain unknown. We combined whole-cell patch-clamp, morphological reconstruction and RNA-sequencing at the individual cell level (patch-sequencing or patch-seq) in a spatially-resolved way, to profile ECIIa neurons across lateral (LEC) and medial EC (MEC) of wild-type (WT) mice and a knock-in mouse model of amyloid deposition, at early stages of amyloidosis. We demonstrated that their intrinsic electrophysiological properties varied gradually along an axis parallel to the rhinal fissure, whereas their synaptic inputs and morphology were less determined by anatomy. Expression of the splice factor and AD risk gene *Rbfox1* and transcription factors *Zbtb16* and *Cux2* correlated with rheobase. We found that Aβ increased neuronal excitability in both regions through distinct changes (lower rheobase in MEC, lower action potential threshold, higher firing frequency and higher excitation/inhibition amplitude ratio in LEC). The changes tended to be concentrated near the rhinal fissure, where tangles first appear in humans. Aβ also downregulated metabolic genes and some gene-function relationships were lost (e.g. *Igf1r* with firing frequency and *Cbln4* with rheobase). Together, these data provide a spatially resolved map of ECIIa neuron function and identify candidate molecular regulators of its early remodeling by Aβ.

## INTRODUCTION

The entorhinal cortex (EC) is central to the formation of new episodic memories, acting as a major interface through which multimodal cortical information is funneled into the hippocampus. In particular, neurons from superficial layer II of EC (ECIIa) integrate and relay multisensory inputs together with spatial and temporal information that are critical for forming memories (Witter et al., 2000; van Strien et al., 2009; Witter et al., 2017). Strikingly, these neurons are among the earliest populations affected during preclinical stages of Alzheimer’s disease (AD). Indeed, although deposition of the amyloid-β (Aβ) peptide, the main constituent of amyloid plaques, is found throughout much of the cerebral cortex, neurofibrillary tangles (NFTs), aggregates of the protein tau, initially only affect neurons of ECIIa (Braak and Braak, 1991; Hyman et al., 1984; Gómez-Isla et al., 1996; Braak & del Tredici, 2015, Selkoe and Hardy, 2016, Llamas-Rodríguez et al., 2022). By the onset of clinical symptoms a large number of these excitatory neurons, which are identifiable by their expression of the Reelin protein, have already degenerated (Gómez-Isla et al., 1996; Mathys et al., 2024; Travaglini et al., 2026). This pattern of selective neuronal vulnerability is a robust yet poorly understood feature of AD.

ECIIa excitatory neurons are remarkably heterogeneous at the molecular (Ramsden et al., 2015; Morello-Megias et al., 2026) and morphoelectrical level (Canto & Witter, 2012 a & b), as well as in their vulnerability to AD. This heterogeneity and the structure of the EC as a whole appears to be well conserved between rodents and primates (Witter et al., 2017, Roussarie et al., 2020; Ohara et al., 2021; Franjic et al., 2022; Ralbovszki et al., 2026; Morello-Megias et al., 2026) making the mouse a suitable model to understand particularities of vulnerable ECIIa neurons. In rodents, multisensory and temporal information on the one hand, and spatial information on the other hand are conveyed by layer IIa neurons from the lateral entorhinal cortex (LEC) and the medial entorhinal cortex (MEC), respectively. The main excitatory neuron type in layer IIa is the fan cell in LEC and the stellate cell in MEC (Tahvildari and Alonso, 2005; Canto and Witter, 2012; Nilssen et al., 2018). Principal neurons across ECIIa exhibit marked differences in their electrophysiological properties (e.g. stellate neurons possess membrane resonance within the theta frequency range, whereas fan cells lack resonant properties) (Alonso and Klink, 1993; Klink and Alonso, 1997; Tahvildari and Alonso, 2005; Canto and Witter, 2012). Last, during preclinical stages of AD in humans, NFTs are preferentially found at the lateral edge of EC, bordering the rhinal and collateral sulci (Braak and Braak, 1995; Llamas-Rodriguez et al., 2022), and in its posterior aspect (Llamas-Rodriguez et al., 2022, Maass et al., 2018), before they appear across the entire EC (of note, due to a different orientation of EC in rodents and primates, posterior EC in human is homologous to MEC in the mouse; and the lateral edge of human EC, bordering the rhinal and collateral sulci corresponds to the area in mouse EC that borders the rhinal fissure). Yet how molecular and functional heterogeneity relate to each other in this population is not known. How amyloid deposition interferes with EC function to eventually lead to NFT formation in certain areas of ECIIa more than in others is also not understood.

The molecular and functional properties of a neuron reflect both its underlying cellular identity and its dynamic physiological state. Cellular identity is the complex outcome from developmental history, anatomical position, and the local cellular environment, whereas neuronal and network activity can further modify gene expression and functional properties. Morphological and intrinsic electrophysiological properties are closely linked to molecular programs regulating ion channels, cytoskeletal organization, synaptic machinery, and intracellular signaling. Hence, integrating molecular, morphological, and electrophysiological measurements at the single-cell level could allow us to understand how gene expression programs modulate morpho-electrical phenotypes under physiological conditions and how these relationships become altered in disease.

Previous studies both in human AD and rodent models of amyloidosis have demonstrated alterations in neuronal structure and circuit physiology, including neuronal hyperexcitability, disruption of excitatory-inhibitory ratio and dendritic retraction (Dickerson et al., 2005; Quiroz et al., 2010; Heggland et al., 2019; Petrache et al., 2019; Chen et al., 2023; reviewed in Llorens-Martín et al., 2014). However, the effects of amyloid on a broad range of functional readouts were never comprehensively assessed in a spatially-resolved manner to evaluate the interplay between regional diversity of the region and cell-type specific impacts of Aβ. Nor have the transcriptional programs that govern morpho-electrical phenotypes and how these gene-function relationships are altered during the earliest stages of Aβ accumulation been determined.

The present study combines whole-cell patch-clamp electrophysiology, morphological reconstruction, and transcriptional profiling in individual cells using patch-sequencing. By studying excitatory neurons across layer IIa of the medial (MEC) and lateral (LEC) entorhinal cortex in wild-type (WT) and in mice with amyloid deposition we can gain insight into the molecular determinants of morphoelectrical diversity under physiological conditions and determine how these relationships are altered during the earliest stages of amyloid accumulation. We choose here to use APP^SAA^ mouse, a knock-in mouse model where a humanized APP carries the autosomal dominant Swedish, Austrian and Arctic mutations (Xia et al., 2022). These mice do not form NFTs but they can be used to study neuronal dysfunction caused by Aβ. Expression of a mutated APP in its endogenous genomic context avoids the confounds of transgenic overexpression models. A substantial body of electrophysiological work has characterized neuronal dysfunction across various amyloidosis models, but the reliance on transgenic overexpression in most of these studies makes it difficult to establish the true temporal succession of Aβ-driven effects, since supraphysiological dosage and non-native expression patterns can accelerate, delay, or reorder when specific functional changes emerge. Because APP^SAA^ mice express mutant APP from its endogenous locus at physiological levels, the sequence of electrophysiological changes we observe is more likely to reflect the actual chronology of events downstream of Aβ accumulation, rather than an artifact of transgene dosage or expression timing (Watamura et al., 2025).

We report the patch-seq based spatially-resolved multimodal analysis of ECIIa neurons in age-matched control and APP^SAA^ mice. We map ECIIa neurons at baseline, showing an anatomical gradient of intrinsic electrophysiological properties that run parallel to the rhinal fissure, and we identify candidate genes that might contribute to the organization of this gradient. We also show that amyloid causes increased neuronal excitability across the board, but also differentially impacts neurons at various positions along an axis orthogonal to the rhinal fissure. The result is a complex pattern of neuronal vulnerability. This publication starts to decipher genes underlying amyloid-related remodeling.

## MATERIALS AND METHODS

### Experimental subjects

Homozygous APP^SAA^ KI (APP B6.Cg-Apptm1.1Dnli/J, Strain #:034711)) and WT mice (C57BL/6J, strain #:000664) were purchased from Jackson Labs. A total of 37 mice (WT females n = 9; WT males n = 10; APP^SAA^ females n = 10; APP^SAA^ males n = 8) were used in this study at approximately 4 months old (106-152 days old). The APP^SAA^ mouse model is humanized in the Aβ region of the APP gene (R684H, F681Y, and G676R mutations) with an additional 3 familial AD mutations (Swedish mutation KM670/671NL in exon 16, and Arctic mutation E693G and Austrian T714I mutations in exon 17) (Xia et al., 2022). Mice were housed in a temperature-controlled facility on a 12:12-hour light/dark cycle with ad libitum access to food and water. All mice were handled in strict adherence to animal care guidelines from the NIH “Guide for the Care and Use of Laboratory Animals” and the “U.S. PublicHealth Service Policy on Humane Care and Use of Laboratory Animals”, as well as according to guidelines from the Boston University Animal science center. All research procedures were approved by the Institutional Animal Care and Use Committee of the Boston University Chobanian & Avedisian School of Medicine (IPROTO202100000007).

### Electrophysiology

#### Slice preparation

Mice were anesthetized with isoflurane and sacrificed by decapitation. Their brains were rapidly removed and immediately immersed in oxygenated (95% O_2_/ 5% CO_2_) ‘choline recovery’ solution containing (in mM): 92 Choline chloride, 2.5 KCl, 1.2 NaH2PO4, 30 NaHCO3, 20 4-(2-hydroxyethyl)-1-piperazineethanesulfonic acid (HEPES), 25 Glucose, 5 Na-ascorbate, 2 Thiourea, 3 Na-pyruvate, 10 MgCl2 and 0.5 CaCl2. While immersed in the solution, the dorsal most region of the brain was sectioned to obtain a flat surface in order to mount the brain for sectioning. Brain slices were cut using a Leica vibrating microtome in ice-cold carbogenated ‘choline recovery’ solution. 300μm thick horizontal slices were obtained containing the entorhinal cortex. Slices were incubated in carbogenated choline recovery solution at 32°C for 10 mins, then transferred to artificial cerebrospinal fluid (ACSF) solution containing (in mM): 25 NaHCO3, 124 NaCl, 1 KCl, 2 KH2PO4, 10 glucose, 2.5 CaCl2, 1.3 MgCl2. Slices were incubated in ACSF at 32°C for 20 mins, and at room temperature (RT) for 30 mins before being transferred to a perfusion chamber on the stage of a Nikon E-600 infrared differential interference contrast (IR-DIC) microscope for patch clamp recordings at 37°C.

#### Whole-cell patch-clamp

For whole-cell patch-clamp recordings of ECIIa neurons, we pulled patch electrode micropipettes (Thermo Fisher Scientific) with a pipette puller (Sutter Instrument #BF150-110-7.5). When submerged in ACSF, micropipettes had a resistance between 3 to 6 MΩ. Micropipettes were filled with potassium methasulfonate (KMS) internal solution containing (in mM): 122 MgKCH3SO3, 2 MgCl2, 5 ethylene glycol tetraacetic acid (EGTA), 10 NaHEPES, and adjusted to approx 7.4 pH using KOH. Biocytin was added to the KMS internal solution (0.25%) to enable cell filling and subsequent morphologic reconstruction. The osmolarity was first adjusted to approx 278 using sucrose. Immediately before recording, the RNase inhibitor RNasin (2μL/mL) was added to reduce RNase activity in the harvested samples, bringing the osmolarity up to 290. The recording ACSF perfusate was maintained at 37°C throughout recordings. Data was acquired with PatchMaster software and EPC10 amplifier (HEKA Elektronik). Signals were low-pass filtered at 10 kHz. Principal cells of ECIIa were visualized under IR-DIC optics. Layer IIa was identified under the IR-DIC as a dense cellular layer found between the acellular layer I and the less dense layer IIb. In addition to their location, layer IIa neurons are distinguishable by their larger soma size and more irregular soma shape compared to interneurons. Recordings were performed at the soma of ECIIa neurons and were always limited to a maximum of 15 minutes. The total number of cells recorded was n=291. Post-hoc visualization of the recorded cells (see below) allowed us to determine that 245 were ECIIa neurons (WT MEC n = 64, WT LEC n = 61, APP^SAA^ MEC n = 61, APP^SAA^ LEC n =59) (Figure 1.c). The other 46 recorded cells were excluded from further analyses.

**Figure 1.**
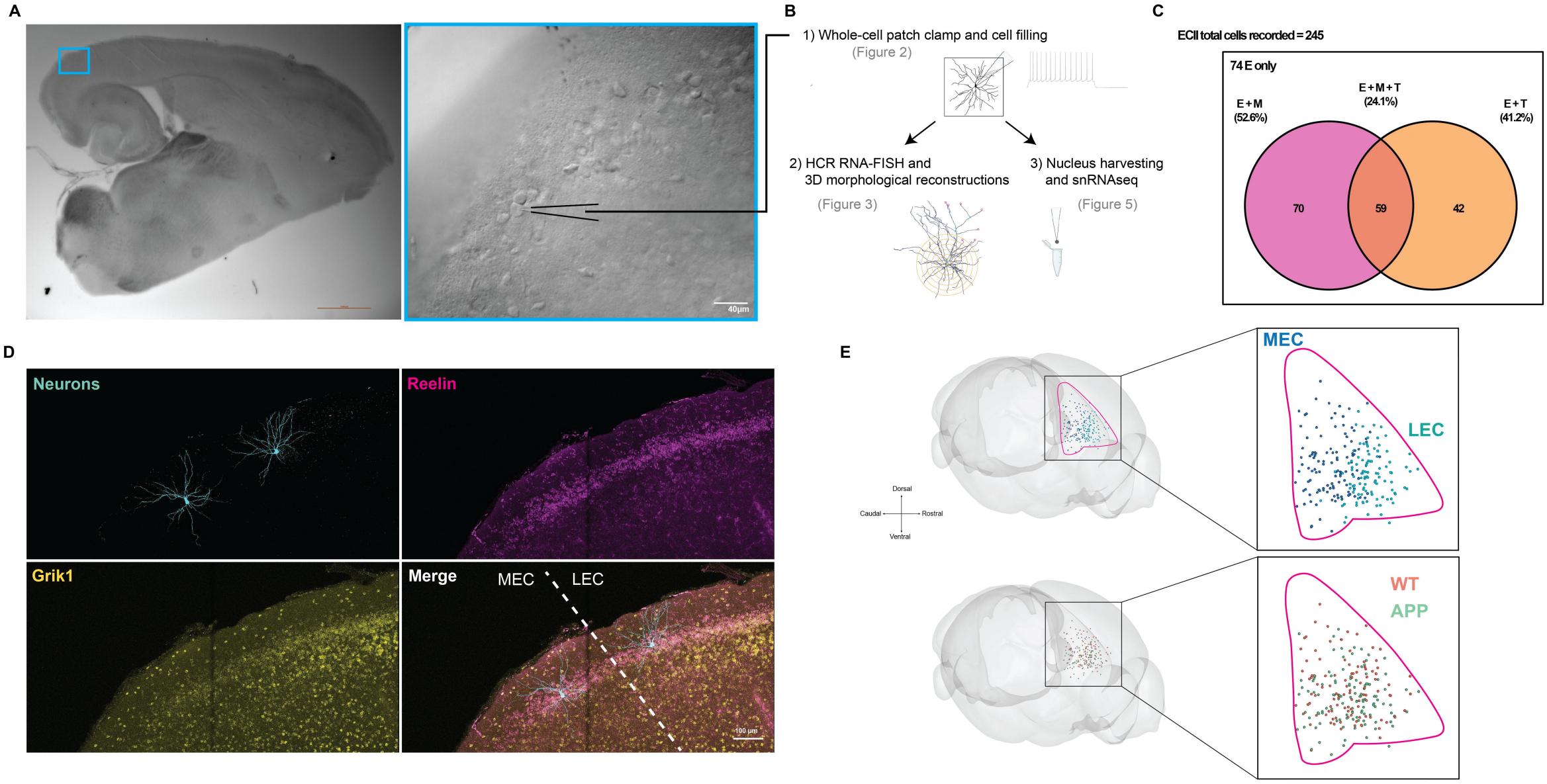
Multimodal experimental design. A) Representative image of a hemisected horizontal mouse slice containing EC (left) and zoomed-in image showing an ECII principal neuron being patched with a schematic micropipette (right). B) Diagram of patch-sequencing pipeline and the three types of data that we obtained: electrophysiology through whole-cell patch-clamp, morphology through biocytin filling while recording, and transcriptomics via nucleus harvest and snRNAseq. C) Summary Venn diagram of the number of cells obtained for each patch-seq category. E: electrophysiology, M: morphology, and T: transcriptomics. D) Representative image of two neurons located in MEC and LEC and the markers that define these regions. E) Neurons were recorded from both hemispheres and we registered them in their respective orientation. We then flipped all neurons from the left to the right hemisphere for visualization purporses. Top: Subset of MEC and LEC neurons located in a 3D mouse brain model. Bottom: Subset of WT and APP neurons located in the 3D mouse brain model.

#### Intrinsic membrane and action potential properties

Whole-cell patch clamp recording protocols were adapted from (Crimins et al., 2012) to collect EC electrophysiological data as comprehensively as possible. Briefly, whole-cell patch-clamp recordings in the current-clamp mode were used to assess passive and active membrane properties. Access resistance was monitored throughout the experiment through the use of low amplitude hyperpolarizing voltage injections under voltage clamp. Passive membrane properties assessed included: input resistance (Rn), resting membrane potential (Vr) and the membrane time constant Tau. Active membrane properties included: rheobase, hyperpolarizing sag potential, and both individual and repetitive action potential (AP) firing properties. Firing properties were measured in a series of 2s current-clamp steps (−220 to 330 pA, 50 pA current steps), a protocol also employed for quantification of firing frequency and sag potential amplitude. Action potential threshold, amplitude, rise, fall and duration were measured on the third action potential elicited at the first current-clamp step that had three or more action potentials.

After acquisition, intrinsic membrane variables were exported using a Matlab script. Briefly, the rheobase is calculated from the estimated injected current at the first action potential detected during a 10s linear depolarizing current ramp (0-200 pA), the input resistance was determined from the slope of a linear fit to the steady-state voltage-current relationship during 200ms-long current steps from -40 pA to 40 pA in 10 pA increments (that did not elicit APs), and the membrane time constant was calculated from a single exponential fit to the response to a current step. The resting membrane potential was calculated as the baseline voltage when the injected current is 0. The depolarizing sag potential ratio was manually measured using the measurement tool in FitMaster analysis software (HEKAElektronik) and using this formula (□□□ =(□□□□□□□ n□ −□□□)/(□□□□□l□□□−□min) as described in Heggland et al., 2019.

Resonance was measured with an impedance amplitude profile (ZAP) by passing a CHIRP wave (wave with continuously shifting frequency over time kept at the same amplitude) while keeping the cell at a holding current calculated as follows: the holding current was reduced by 8 pA when the membrane potential was maintained at −75 mV before the CHIRP. The stimulus consisted of a 20-second sinusoidal stimulus of 40 pA amplitude with linearly increasing frequency (0 to 20 Hz).

#### Spontaneous excitatory and inhibitory postsynaptic currents (sEPSCs and sIPSCs)

In voltage-clamp mode, sEPSCs were recorded for 2 minutes at a holding potential of -80mV and sIPSCs were recorded for 2 minutes at a holding potential of -30mV. sEPSCs were largely blocked by the application of the AMPA receptor antagonist DNQX (10 μm) and sIPSCs were largely blocked by the GABA A receptor antagonist bicuculline methiodide (10 μm; not shown). Synaptic current properties were obtained using the MiniAnalysis event detection software (Synaptosoft, Decatur, GA, USA) with threshold for event detection set to 5 pA and manually supervised. For each cell, frequency and amplitude were quantified. Amplitude was calculated by averaging the individual measurements for each event across the recording period, and frequency we measured the total number of events over 2 minutes of recording.

#### Nucleus harvesting

Whole-cell patch-clamp recordings were limited to a maximum of 15 minutes before harvesting the nucleus for transcriptomics. In order to suction the nucleus into the micropipette, a negative pressure of approximately 1 cL was applied while carefully observing the soma shape and the stability of the cell membrane. Immediately after extracting the nucleus out of the tissue and recording chamber, the micropipette tip containing the nucleus was broken in a PCR tube containing 1 μL of Reaction Buffer from the SMART-seq mRNA Library Prep (LP) kit with unique molecular identifiers from Takara, and flash frozen on dry ice. Harvested nuclei were kept at -80°C until snRNA sequencing.

### Post-recording tissue processing for filled neuron visualization, in-situ hybridization and confocal imaging

#### Tissue processing

Following whole-cell patch clamp recording and nucleus harvesting, slices were fixed between filter paper discs in a 24 well plate containing 4% paraformaldehyde (PFA) in 0.1 M phosphate buffered saline (PBS) at 4°C overnight (at least 12 h). After three 10 min washes with 0.1 M phosphate-buffered saline (PBS, 9g of NaCl in 1 L of ultrapure water), slices were incubated in 1% Triton X-100 for 3h at RT. Slices were then incubated overnight at 4°C with Alexa-405 coupled Streptavidin in PBS (1 μL in 500 μL of PBS) to stain biocytin-filled neurons, following three 10 min washes with 0.1 M PBS to remove unbound streptavidin. Slices were kept at -20°C in cryoprotectant solution (30% ethylene glycol, 30% glycerol, 40% 0.05 M phosphate buffer (pH 7.4)) until processed for in-situ hybridization (ISH).

#### Fluorescence in-situ hybridization

For *post hoc* localization of the recorded cells, we performed ISH on thick fixed slices using the hybridization chain reaction technology (HCR RNA-FISH V3, Molecular Instruments), which we adapted for 300 um brain slices. Briefly, after 3x5 min washes of 0.1 M PBS at RT, slices were dehydrated in sequential steps with methanol in PBS-T (0.1% Tween-20) (25%, 50%, 75%, 100%, and 100%) and then stored in 100% methanol at -20°C overnight. Tissue was then rehydrated in increasing dilutions of methanol in PBS-T (75%, 50%, and 25%), followed by five 5min washes in PBS-T. After rehydration, slices were incubated in proteinase K (30 μg/mL) in PBS-T for 15 min at RT. After 2 washes in PBS-T, tissue was post-fixed in 4% PFA for 20 min at RT and washed 5 times in PBS-T for 5 min at RT. Individual slices were then transferred to 1.5 mL Eppendorf tubes (2-3 slices per tube) and incubated in 500 μL of pre-warmed probe hybridization buffer at 37°C for 30 min in an Eppendorf Thermomixer. 2 μL of each probe (Reln (accession #NM_001310464.1) and Grik1 (accession #NM_001405028.1) HCR custom probes, probe set size = 20) was mixed to 500 μL of probe hybridization buffer and slices were incubated overnight at 37°C. After washing with probe wash buffer for 15 min 4 times at 37°C, slices were washed with 5X saline-sodium Citrate (SSC) supplemented with 0.1 % Tween-20 (5X SSC-T) twice for 5min at RT. Slices were then incubated in amplification buffer for 30min at RT following an overnight incubation of hairpin solution (10μL of h1 and 10 μL of h2 per 500 μL of amplification buffer) at RT in the dark. The amplifier fluorophores for Reln and Grik1 were 488 and 647, respectively. After 5 washes in SSC-T (2x5 min, 2x30 min and 1x5 min), slices were mounted in Prolong Gold antifade mounting medium (Invitrogen) in the same orientation as when the tissue was positioned in the perfusion chamber, and coverslipped using a Number 0 cover glass (Thermo Scientific). Slides were allowed to cure at RT for 7 days before sealing coverslip with nail polish and allowed an extra 24 h drying time before confocal imaging.

#### Confocal imaging of fluorescence in-situ hybridization markers

Following ISH, we performed confocal imaging to locate previously recorded neurons in their precise location of the EC. We first obtained images of the recorded neurons and the ECII molecular markers using an Olympus Fluoview FV3000 microscope with the following parameters: 20x z-stacks: 1024 x 1024, 0 zoom, X=0.6215 μm/pix x Y=0.6215 μm/pix x Z=1 μm/pix voxel size (optical resolution: X=0.3399 μm/pix, Y= 0.3399 μm/pix, and Z=1.9359 μm/pix). Pinhole size was 1 AU. The laser settings were as follows:, 405 (415-455nm) laser power = 0.5 %, HV = 580 V; 488 (500-540nm) power = 1 %, HV = 600 V; and 647 (650-720nm) power = 1 %, HV = 600V. In order to register the recorded cells’ location in the ABBA pipeline (explained below), we imaged complete hemisected brain slices without a z-stack but with the same parameters. After imaging, Z-stack images were deconvoluted using the Cellsense by Olympus software to reduce background noise due to light scatter in the z direction.

#### Confocal imaging of biocytin filled neurons

Finally, individual neurons were imaged in high resolution (40x z-stacks: 1024 x 1024, 0 zoom, X=0.3107 μm/pix x Y=0.3107 μm/pix x Z=0.3 μm/pix voxel size) for whole cell morphological reconstruction (explained below). Pinhole size was 1 AU. We used the laser 405 with a power = 0.3 % and HV = 580 V. After imaging, Z-stack images were deconvoluted using the Cellsense software to reduce background noise due to light scattering in the z direction.

### Whole-cell three dimensional (3D) morphology reconstruction and morphological classification

Individual images containing our cells of interest were imported into Neurolucida 360, and the neuronal soma and dendritic arbors were reconstructed in 3D with the semi-automated tool, generating a DAT file. By importing this DAT file into Neurolucida explorer, the neuronal morphology was quantitatively analyzed including measurements such as total dendritic terminals, total dendritic length, dendritic complexity, convex hull volume and Sholl analysis. The total number of ECII neurons with complete morphology was n = 129 (WT MEC n = 37, WT LEC n = 28, APP^SAA^ MEC n = 34, APP^SAA^ LEC n=30).

For morphological classification, we first determined the regional location of the neurons and then categorized them. We classified all ECIIa neurons in four different categories according to the following criteria: MEC stellate and horizontal tripolar neurons: horizontal tripolar cells had a more horizontally elongated soma than stellate cells with “horn-like” superior dendrites, and they only had 3 to 4 primary dendrites exiting the soma. The soma of stellate cells was elongated in a vertical direction, and had many “basal” dendrites pointing away from the pia. LEC fan vs multiform cells: fan cells only had “apical” dendrites oriented towards pia and primary dendrites exiting horizontally. Some of these primary dendrites branched and secondary dendrites eventually extended away from the pia towards deeper layers but if the primary dendrite exclusively extended towards the pia or parallel to it we still considered the cell to be fan shaped initially because there wouldn’t be “basal” primary dendrites in fan cells. For multiform cells we generally saw a “skirt” or “horse-tail” looking dendritic tree towards one side of the basal side of the neuron (Figure 3b for reference).

**Figure 2.**
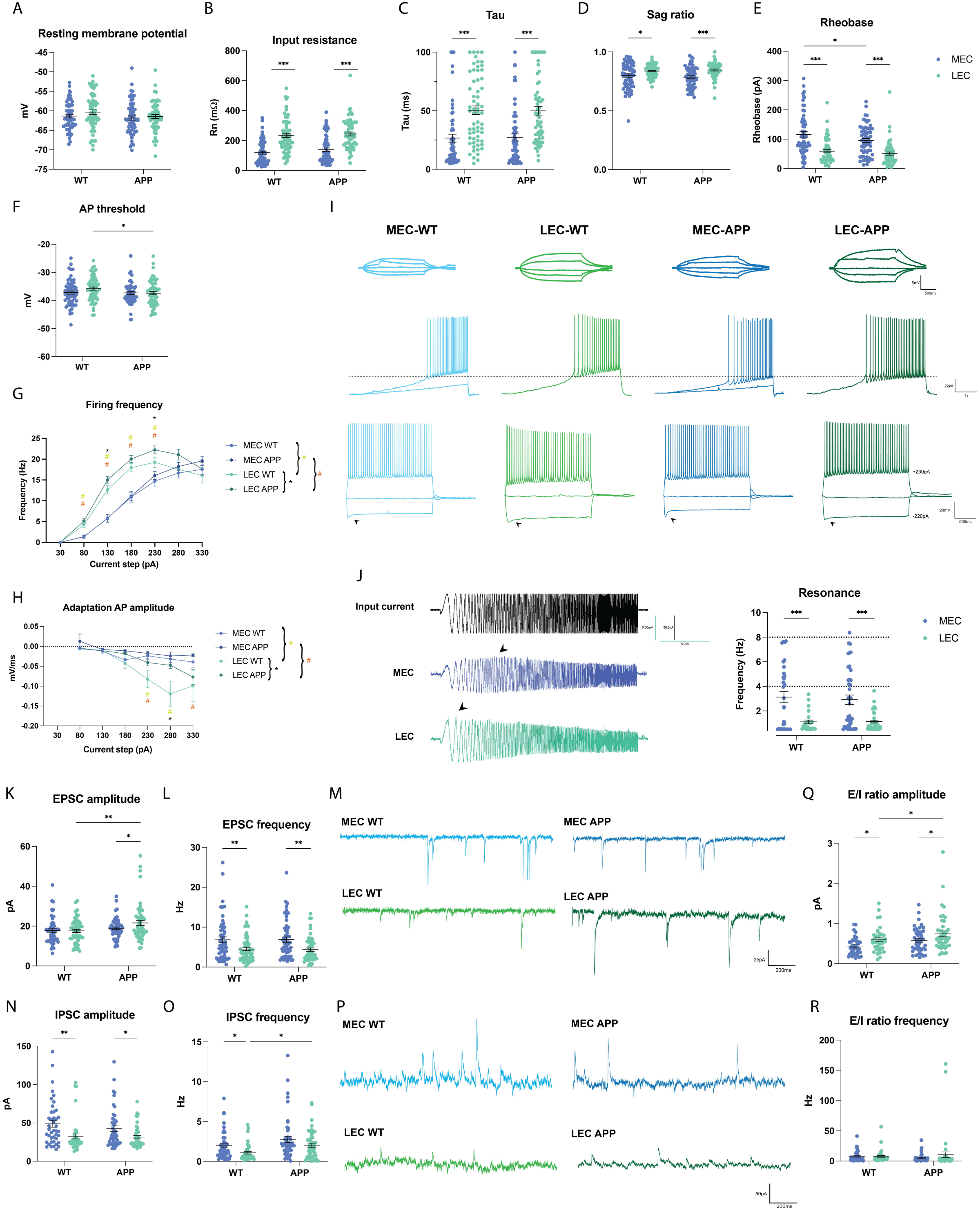
Electrophysiological properties of WT and APP ECII neurons. A) Plot of resting membrane potential. B) Plot of input resistance. C) Plot of time constant tau. D) Plot of sag ratio. E) Plot of rheobase. F) Plot of action potential threshold measured on the third action potential of the first current step to elicit 3 or more action potentials. G) Plot of mean firing frequency as a response to increasing current steps. H) Plot of action potential amplitude adaptation to increasing current steps. I) Representative voltage responses of input resistance (top panel), rheobase (mid panel) and firing frequency and sag (bottom panel). (J) Representative traces of a MEC cell resonating in the theta spectrum (blue) and a LEC cell resonating at a lower frequency (turquoise) (left) and plot of resonant frequency (right). Dotted lines represent the theta frequency range. K) Plot of excitatory post-synaptic current amplitude. (L) Plot of excitatory post-synaptic current frequency. M) Representative traces of sEPSCs in MEC WT top left, MEC APP top right, LEC WT bottom left and LEC APP bottom right. (N) Plot of inhibitory post-synaptic current amplitude. O) Plot of inhibitory post-synaptic current frequency. P) Representative traces of IPSCs in MEC WT top left, MEC APP top right, LEC WT bottom left and LEC APP bottom right. Q) Plot of excitatory/inhibitory ratio amplitude. R) Plot of excitatory/inhibitory ratio frequency. * *p*-value < 0.05, ** *p*-value<0.01, *** *p*-value<0.001. Vr, Rn and Tau: MEC WT n =62, APP n=61, LEC WT n=61, APP n=58. Rheobase: MEC WT n =62, APP n=60, LEC WT n=60, APP n=58. Sag: MEC WT n =63, APP n=61, LEC WT n=61, APP n=59. Firing frequency: MEC WT n =62, APP n=61, LEC WT n=61, APP n=59. AP threshold: MEC WT n =61, APP n=61, LEC WT n=60, APP n=59. Resonance: MEC WT n =32, APP n=42, LEC WT n=25, APP n=42. sEPSC amplitude and frequency: MEC WT n =55, APP n=54, LEC WT n=55, APP n=54. sIPSC amplitude and frequency MEC WT n =42, APP n=48, LEC WT n=42, APP n=46. E/I ratio amplitude and frequency: MEC WT n =41, APP n=43, LEC WT n=38, APP n=45.

**Figure 3.**
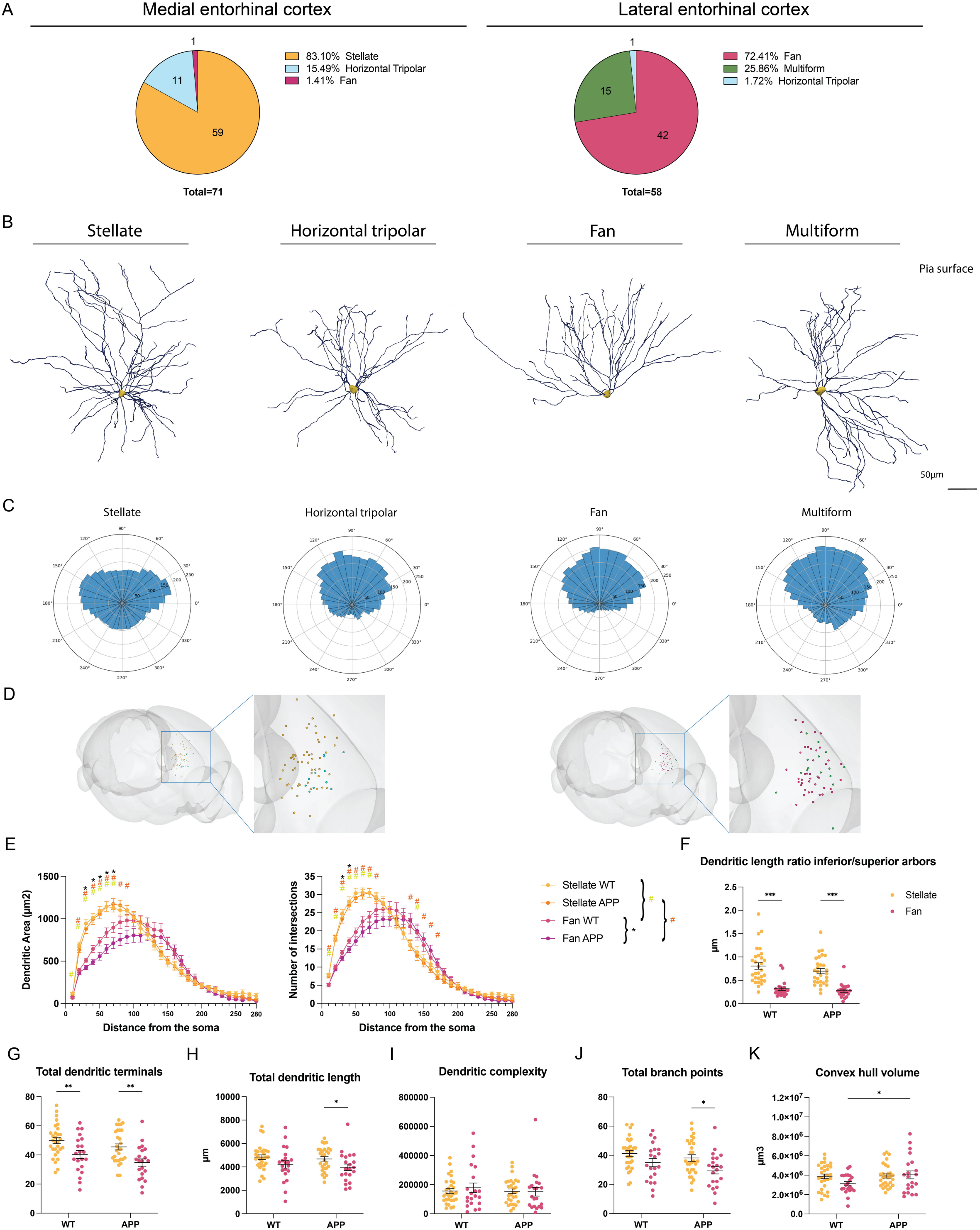
ECII neuron morphological features in WT vs APP. A) Proportion of stellate and horizontal tripolar cells in the MEC, left, and proportion of fan and multiform cells in LEC, right. B) Representative 3D reconstruction of the soma and dendritic arbors of (from left to right) stellate, horizontal tripolar, fan and multiform cells. C) Polar plot of the total dendritic arbor length at each 10o angle of (from left to right) stellate, horizontal tripolar, fan and multiform cells. Each polar plot represents the mean dendritic arbor for each cell type. D) Registered stellate (yellow) and horizontal tripolar (blue) cells, left, and fan (magenta) and multiform (green) cells, right, in 3D mouse brain model. E) Sholl analyses the total dendritic area (left) and the number of intersections (right). F) Plot of the dendritic length ratio of dendrites in the lower half / the upper half arbors. (G) Plot of total dendritic terminals. (H) Plot of total dendritic length. (I) Plot of dendritic complexity. (J) Plot of total branch points. (K) Plot of convex hull volume. * *p*-value < 0.05, ** *p*-value<0.01, *** *p*-value<0.001. Polar plot: stellate n=59, horizontal tripolar n=11, fan n=41, multiform n=15. E-K: stellate WT n=30, stellate APP n=29, fan WT n=21, fan APP n=21.

Even though we used the anatomical location of the neurons to determine their morphological type, there were two cells whose morphology didn’t agree with the categorization criteria. For instance, we found one fan cell in MECIIa and one horizontal tripolar cell in LECIIa.

### Determination of cell location

When biocytin-labeled cells were visible in the fixed slices (n=225), we used *Reln* and *Grik1* stainings in order to determine the precise location of the cell. The *Reln* staining, which identifies layer IIa, allowed us to ascertain that the cell was located within this layer. The appearance of the *Reln* staining is very different in LEC and MEC with much lower expression in the MEC, and denser and more packed *Reln*-positive cells in the LEC. The *Reln* staining therefore allowed us to determine if the cell was located in the MEC or in the LEC. Although we previously showed that Grik1 was expressed at highest levels in the ventral-most aspects of LECIIa, it is expressed in the entire LECIIa and not in MECIIa. We therefore verified that all cells determined to be located in the LEC using *Reln* were also surrounded by Grik1-expressing neurons. For the cells (n=18) where no biocytin was available we relied on sketches obtained during patching along with our *post hoc Reln* and *Grik1* stains to determine the location of the cell.

Additionally, horizontal hemi-sections containing a subset of our recorded neurons were imaged at the plane where the soma was found and registered using the Aligning Big Brains & Atlases (ABBA) tool from the Allen Institute (Chiaruttini et al., 2025). The Allen Brain Atlas Common Coordinate Framework (CCFv3) was used as the reference atlas (Wang et al., 2020). We manually applied fine adjustments using BigWarp. Atlas annotations were exported to QuPath, and we confirmed neuronal location in the 3D brain space (Bankhead et al, 2017). Each cell was marked as a detection, and coordinates were generated based on the Allen Brain Atlas CCFv3. Coordinates were exported and processed using a Python script to plot these cells onto a 3D mouse model. Brainrender, a Python package, was used for 3D rendering of the Allen mouse brain.

For all spatial analyses, we only included cells that we were able to obtain coordinates for with the ABBA tool, and that were located within the entorhinal cortex mesh from the Allen reference atlas (we identify in Supplementary Table 1 the cells excluded from the spatial analysis).

#### Definition of the rhinal fissure region of interest

We first defined the rhinal fissure region of interest (ROI) as the contact border of the following regions in the Allen reference atlas: ENT, VISpl, VISpor, PERI and ECT. The outer edge of the contact ROI was trimmed by five face-adjacency rings. This reduced peripheral wrapping of the selected surface and produced a narrower reference focused on the intended rhinal fissure border. The rhinal fissure centerline was defined as a curved line passing through the middle of the ROI, along its length. *Calculation of cell position along various axes (X, Y and Z are the coordinates in the Allen referential). Dorsoventral axis.* To calculate the position of cells along the dorsoventral axis, we set a reference plane at the most dorsal coordinates from the Allen reference atlas entorhinal cortex mesh and calculate distance from that plane d = Yplane − Ycell. *Rostrocaudal distance along the rhinal fissure.* We located the nearest point to the cell on the rhinal fissure ROI and projected this point onto the rhinal fissure centerline. Last, we calculated the cumulative polyline arc length at the projected point, using the rostralmost point of the rhinal fissure centerline as arc zero. *Distance to the rhinal fissure.* For each cell, we obtained the coordinates of the previously obtained point nearest to the cell on the rhinal fissure ROI. We then calculate the unrestricted 3D straight-line distance between that point and the cell: d = sqrt((ΔX)² + (ΔY)² + (ΔZ)²). Schematic highlighting distance calculations are found in Extended data 2, 3 and 4 respectively.

### Statistical analyses for electrophysiological and morphological properties

Unless otherwise stated, whole-cell patch-clamp and morphological data statistical analyses were performed using GraphPad Prism 11.0. For grouped analyses we used a 2-way ANOVA with post hoc comparisons. For firing pattern and sholl analyses we used a Mixed-effects analysis with post hoc multiple comparisons. When testing sex differences we performed a 3way ANOVA. Additional analyses were performed in Python. These included Spearman correlations between morpho-electrical properties (p-value) and also Spearman correlations between these variables and the dorsal-ventral axis and the rostral-most axis perpendicular to the rhinal sulcus (p-value and the FDR calculated with Benjamini Hochberg method).

Resonance frequency and sharpness of resonance tuning were obtained with Python. Resonant frequencies and their sharpness were calculated following the equations described in Erchova et al., 2004. The frequency at which a cell resonates was described as the input frequency corresponding to the highest impedance (Giocomo et al., 2007). Only one cell was excluded from the resonance analysis (LEC APP^SAA^) because a reliable resonance measurement could not be obtained. The AP amplitude adaptation (rate of change of AP amplitude over time) was calculated as: (amplitude of the last AP-amplitude of the first AP)/(time at which the last AP happened/time at which the first AP happened). For the analysis of the synaptic data, sEPSCs and sIPSCs “bursting” cells (those neurons with 3 or more bursts of events over 2 minutes of recording, representing 24.71% of neurons for sIPSCs and 5.04% of neurons for sEPSCs) and “non-bursting” cells (75.28% of neurons for sIPSCs and 94.95% for sEPSCs) were combined and analyzed together for power. The mean dendritic length ratio between inferior dendrites and superior arbors was calculated using the dendritic length every 10° from the polar plot with 0-180° defining the inferior half and 180-360° being the superior half. The Sholl analysis was performed for those radii for which there were three or more data points per subgroup.

### RNA sequencing

Harvested nuclei were thawed on ice. Sequencing libraries were prepared using the SMART-Seq mRNA Library Prep (LP) kit with unique molecular identifiers from Takara following the manufacturer’s protocol with one main difference: use of a double-sided bead purification instead of normal purification in step VI.C. 1μL of Oligo-dT primers and 8.5μL of nuclease-free water were added to each tube before proceeding to first-strand cDNA synthesis. For PCR amplification of the cDNA, 20 cycles were performed. After purification of the cDNA using ampure XP cleanup beads, we quality-checked cDNA using a bioanalyzer high-sensitivity DNA chip. We proceeded to library preparation with all cells for which we obtained >100pg/ul of cDNA. For samples containing <300pg/μL we used 8μL of cDNA for library preparation. For samples >300pg/μL we calculated the necessary volume (to obtain 0.3 ng/μL) before proceeding to library preparation with unique dual indexes. After library amplification, we performed double-sided bead purification of the libraries as follows, to remove low- and high-molecular weight fragments: beads were added at a 0.4x ratio and after magnetic separation, the supernatant was recovered (removal of high molecular weight fragments). A second 0.4x bead addition was applied to the supernatant, bringing the cumulative ratio to 0.96x. Beads were washed (removal of low molecular weight fragments) and libraries were eluted in 25ul of nuclease free water. Last, libraries were validated with a high-sensitivity DNA bioanalyzer chip. Libraries were multiplexed at equimolar ratios and sent for sequencing at the BU microarray and sequencing resource center at Boston University. We had them sequenced on a NextSeq 2000 P2 flow cell, 50 base pairs, paired end reads. A minimum of 2 million reads were obtained per library. The total number of ECII neurons with transcriptomics was n = 101 (WT MEC n = 24, WT LEC n = 27, APP^SAA^ MEC n = 24, APP^SAA^ LEC n =26). We didn’t exclude any ECII cell with transcriptional data.

### RNA sequencing data analysis

#### RNA-sequencing pre-processing

Patch-seq fastq files were processed using Takara’s Cogent NGS Analysis Pipeline v3.1 and aligned to the mm39 mouse genome provided with the pipeline. The pipeline generated RDS files and count matrices containing total counts (geneCounts_exon_plus_intron), exon-only counts (geneCounts_exonOnly), and transcript-level counts (isoformCounts). We detected a median of 9652 genes per cell.

#### RNA-seq quality check

To assess the quality of our data, we performed a principal component analysis on our cells and assessed whether depth of sequencing, the count of sequenced cDNA (unique molecular identifiers) or the number of detected genes could explain the variance between samples. Samples did not appear to separate based on these factors. On the other hand, we found that samples segregated based on ratio between intronic and exonic sequencing reads, as well as based on the percentage of mitochondrial reads. A nucleus devoid of cytoplasm is expected to have a high ratio of intronic/exonic reads, and no mitochondrial RNA reads. When harvesting the nucleus of each recorded cell, various levels of cytoplasmic contamination can occur, confounding the overall sequenced RNA. Intronic reads are virtually absent in the cytoplasm, and we therefore restricted our analysis to them, excluding exonic and mitochondrial RNA reads (Supplementary figure 5b). With intronic reads only, we obtained a median of 6001 detected genes per cell. The neuronal marker genes *Rbfox3* (NeuN) and *Map2*, and the ECIIa marker gene *Reln* were detected in > 90% of our nuclei.

For downstream analyses, we used intron counts, calculated as total counts -exon counts. This choice was based on initial QC of exon/intron count ratios; cells with relatively high ratio also have a higher percentage of mitochondrial reads and represent cells with higher cytoplasm/nucleus material ratio. Restricting our analyses to intronic reads effectively filters out cytoplasmic contamination and reduces this potential confound. The resulting intron-count matrix was used for differential-expression analyses and to derive the expression values used in the linear-model analyses.

#### Differential gene expression analyses

Differential-expression analysis was performed using DESeq2 v1.50.2 in R v4.5.2. Low-expressing genes were filtered independently for each comparison, with genes retained if they had raw counts > 0 in at least 25% of the samples included in that specific analysis. The filter was therefore recalculated each time using only the relevant samples. For the Patch-seq dataset, MEC versus LEC differential expression was evaluated with WT and APP^SAA^ cells pooled together and separately. APP^SAA^ versus WT differential expression was also evaluated with MEC and LEC cells pooled together and separately within MEC and LEC cells. For the gene set enrichment analysis, fast pre-ranked gene set enrichment analysis (FGSEA) was run from the full differential expression results. Genes were ranked from highest to lowest log2 fold change from the entire list of DEseq2 results. No differential-expression significance cutoff was applied before creating the ranked list. We used the Mouse MSigDB M5 Gene Ontology collection, containing Biological Process, Cellular Component, and Molecular Function gene sets together. The GMT file was m5.go.v2026.1.Mm.symbols.gmt, using Mouse/MGI gene symbols from Mouse MSigDB v2026.1.Mm. Gene sets were loaded with fgsea v1.36.2 using fgsea::gmtPathways, and enrichment analysis was performed with fgsea::fgsea using the gene list ranked by avg_log2FC. Gene sets were restricted to sizes of 15–500 genes. A random seed was set before FGSEA.

For the single-nucleus RNAseq dataset that we compared Patch-seq data to, differential expression was performed using pseudobulk count data rather than individual cells. Counts were aggregated according to the original sample identity and the MEC or LEC cluster annotation, producing sample-level pseudobulk gene-count matrices for the MEC versus LEC comparison.

#### Gene–property linear-model analysis

Linear models were used to test associations between Patch-seq gene expression and electrophysiological or morphological properties. *Filtering and statistical criteria for linear models.* Before modeling, low-expression genes were filtered using the untransformed count per million (CPM) matrix.

Genes were retained if CPM > 1 in at least 10% of matched Patch-seq cells, after which retained genes were transformed using log2(CPM + 1). Gene–property combinations were modeled only when there were at least five complete observations and nonzero variance in both the gene-expression and property measurements. Multiple-testing correction was performed using the false discovery rate (FDR) across genes within each property and model/group comparison. *Linear-model analysis.* Gene expression was represented as log2(CPM + 1), while cellular properties were standardized as z-scores. For each gene–property pair, the cellular property (P) was modeled as the dependent variable and gene expression (G) as the predictor. The analysis used two main model types:

- Global model: tested the overall gene–property association across the included cells (P ∼ G).
- Interaction model: tested whether the gene–property relationship itself differed between groups, such as MEC versus LEC or WT versus APP^SAA^ (Supplementary figure 5a).

These models were evaluated for region, genotype, and the combined region– genotype groups (LEC-WT, LEC-APP, MEC-WT, and MEC-APP). For interaction models, group-specific gene-expression slopes (β estimates), standard errors, and *p*-values were obtained using emmeans::emtrends().v2.0.4. Linear-model analyses were performed using stats::lm() of R, with group-specific slopes estimated using emmeans::emtrends(). P-values were adjusted for multiple testing using the Benjamini-Hochberg FDR across genes separately for each cellular property and model term. For interaction models, FDR correction was applied separately to the group-specific slope p-values obtained using emmeans::emtrends() for each property and group.

## RESULTS

### Multimodal investigation of ECIIa neurons in wild-type and APP^SAA^ mice: experimental design

An extensive body of literature has investigated the effects of Aβ on neuron function. Nevertheless, the use of transgenic overexpression mouse models, the study of a restricted set of functional properties, and of regional subsets of ECIIa neurons has limited the understanding of the earliest effects of Aβ on the heterogeneous population of vulnerable ECIIa neurons. We thus undertook a broad multimodal survey of these neurons at baseline to better grasp the organization of this neuron population, central in AD, and in a disease-relevant knock-in (KI) mouse model, the APP^SAA^ mouse. Using patch-sequencing, we set out to simultaneously measure electrophysiological, morphological and transcriptional properties at the single cell level. We performed whole-cell patch-clamp recordings of ECIIa neurons in horizontal hemisected brain sections, measuring both intrinsic properties and synaptic inputs, while filling the neurons with biocytin for morphological analysis. At the end of the recording, the neuron nucleus was harvested for transcriptional profiling, and the slice was stained by ISH for *post hoc* confirmation of layer IIa localization and determination of MEC vs. LEC identity (Figure 1a-b). Of the 245 ECII neurons recorded, we obtained 74 cells with electrophysiology only, 70 with electrophysiology and morphology, 42 with electrophysiology and transcriptomics, and 59 with electrophysiology, morphology, and transcriptomics (Figure 1c). For all recorded neurons, we stained the slice for *Reln* and the LECIIa specific marker *Grik1* by ISH to locate the EC subregion of origin and registered the slice within the Allen Institute Brain Common Coordinate Framework (CCFv3) to obtain cell coordinates (Figure 1d-e). To characterize the deposition of amyloid in APP^SAA^ animals at the age we analyze in this study, we performed immunofluorescence for the Aβ peptide. At 4 months, amyloid plaques are starting to form in the EC (Xia et al., 2022). At this age, we find significant plaque accumulation in the EC at similar levels in LEC and MEC (Supplementary figure 1), consistent with a recent survey of amyloid deposition throughout APP^SAA^ mouse brain (Sloan et al, 2026).

### Intrinsic properties of ECIIa neurons: marked differences between LEC and MEC at baseline and amyloid-mediated increase in excitability in both areas

We first sought to comprehensively describe ECIIa neuron physiology in WT mice in the absence of amyloid. In agreement with previous literature (Tahvildari and Alonso, 2005; Canto & Witter, 2012 a & b), we found major differences between MEC and LEC cells in WT mice, with significant differences in most intrinsic properties measured. While the mean resting membrane potential (Vr) did not differ between MEC and LEC (Figure 2a, all data in Supplementary Table 1 and statistical results in Supplementary Table 2), the mean input resistance (Rn) and mean membrane time constant ( ) were higher in LEC compared to MEC neurons (Figure 2b-c, i). A characteristic of EC neurons is the ability of a strong hyperpolarizing current to evoke a non-linear depolarizing sag potential, which we observed in all our ECIIa neurons. The sag was larger (lower sag ratio) in MEC compared to LEC neurons in WT, as previously demonstrated by Canto & Witter., 2012 a & b, Shay et al., 2012, Heggland et al., 2019 (Figure 2d). ECIIa neurons appeared more excitable in LEC vs. MEC cells, as the mean rheobase, defined as the minimum current needed to elicit an action potential (AP), was higher in MEC (Figure 2e). The mean AP firing frequency was also higher in LEC compared to MEC, with a frequency-current (F-I) curve in LEC shifted leftward and with a steeper slope than in the MEC (Figure 2g). In addition, LEC neuron firing frequency reached asymptote at 230pA and then declined at higher current steps (reflecting firing rate adaptation) while MEC cells did not reach asymptote even at the highest current steps. Potentially contributing to the higher firing frequency, we found a significantly lower slow afterhyperpolarization potential (sAHP) in LEC (Supplementary figure 2b). It was accompanied by a significantly longer AP duration (Supplementary figure 2c). Moreover, the rate of AP amplitude adaptation, comparing AP amplitude between the end and the beginning of each current step was greater in LEC vs. MEC neurons (Figure 2h, i). A well-known particularity of MECIIa neurons not found in LEC is their intrinsic membrane resonance. We indeed found that 80.6 % of MECIIa neurons with resonance sharpness > 1.2 (threshold used by Erchova et al., 2004) displayed membrane resonance in the theta range (5.83 Hz on average), while no LECIIa neuron resonated in this frequency range (Figure 2j and supplementary figure 2i). Altogether, ECIIa neurons display region-specific intrinsic electrophysiological properties, with LEC neurons showing consistently greater excitability than MEC neurons across multiple passive and active membrane properties. The differences in time constant, sAHP and resonance in the theta range also suggest that MECIIa neurons will respond with greater selectivity to temporally precise inputs while LECIIa neurons might be able to broadly integrate inputs lacking temporal structure.

In contrast with the strong regional differences seen in intrinsic neuronal physiology, amyloid affected a narrower set of properties. Overall, it had no effect on passive membrane properties of ECIIa neurons (Figure 2a-d). On the other hand, we found several active properties that differed in APP^SAA^ vs. WT mice, in a region-specific way. In MECIIa but not in LECIIa neurons, the rheobase was significantly lower in the presence of amyloid (Figure 2e). In LECIIa neurons, AP threshold was significantly lower in APP^SAA^ vs. WT mice (Figure 2f). In LECIIa but not MECIIa neurons, the firing frequency at intermediate current steps was significantly higher in APP^SAA^ mice, with higher maximum firing frequencies reached in the presence of amyloid (Figure 2g). LECIIa still displayed AP amplitude adaptation in the firing train at the highest current steps, but the AP amplitude adaptation was significantly smaller in LECIIa APP^SAA^ mice than in WT (Figure 2h). Altogether, and in spite of major differences in baseline intrinsic properties between MEC and LEC, we find that amyloid will likely have a comparable effect in LEC and MEC albeit through different mechanisms: both MECIIa and LECIIa neurons will be recruited more readily (via rheobase and AP threshold respectively). Only LECIIa will display higher firing frequency and less amplitude adaptation.

Last, we tested if sex affects the physiology of ECIIa neurons: we found a significant effect of sex on rheobase (higher in females than males) as well as an interaction between sex and region on membrane time constant tau (higher in LEC than MEC in male, both in WT and APP^SAA^ cells), suggesting limited but significant effects of sex on ECIIa function (Supplementary Table 3).

### Synaptic inputs of ECIIa neurons: marked differences between LEC and MEC at baseline, amyloid-mediated remodeling in LEC neurons exclusively

In addition to intrinsic properties of ECIIa neurons, we recorded spontaneous inhibitory and excitatory synaptic events in these neurons. The amplitude of spontaneous excitatory postsynaptic currents (sEPSCs) did not differ between MECIIa and LECIIa (Figure 2k), but they were more frequent in MECIIa (Figure 2l). Figure 2m shows representative traces of sEPSCs. Both the amplitude and the frequency of spontaneous inhibitory postsynaptic currents (sIPSCs) were significantly greater in MEC than in LEC (Figure 2n-o). Representative traces of sIPSCs are shown in Figure 2p. We then evaluated the net result of these changes in excitatory and inhibitory inputs by calculating the excitatory/inhibitory (E/I) ratio for amplitude and frequency. We found a smaller E/I amplitude ratio in MEC than LEC (Figure 2q), and no difference in the E/I frequency ratio between MEC and LEC in WT (Figure 2r). Overall, MECIIa neurons appear to have more numerous or more active synaptic inputs than their LECIIa counterparts. They receive more excitatory inputs, but are more heavily gated by inhibitory inputs. Overall, the ratio is more skewed towards inhibition for MEC than for LEC.

Unlike intrinsic properties, synaptic inputs seemed to be strongly affected by the presence of amyloid, but exclusively in LECIIa neurons. We found a significant increase in sEPSC amplitude and sIPSC frequency in LECIIa neurons in the presence of amyloid, while sEPSC frequency and sIPSC amplitude were unchanged (Figure 2k-o). These changes resulted in a significant increase in the E/I amplitude but not frequency ratio in LECIIa neurons (Figure 2q,r). None of the excitatory or inhibitory synaptic input measurements were found to be affected by amyloid in MECIIa neurons (Figure 2q-r and supplementary figure 2). We also tested for sex differences in synaptic inputs and found no sex effect on any of the synaptic measurements and no interaction between sex and genotype or region (Supplementary Table 3).

To sum up our analysis of electrophysiological properties of ECIIa neurons, we find that the two neuronal populations in LEC and MEC differ in their intrinsic properties and their synaptic inputs. They are also impacted very differently by the presence of amyloid, although in both subpopulations the changes measured correspond to an increase in excitability of ECIIa neurons. In LEC, our results suggest that amyloid could have an effect both on increasing the excitability of ECIIa neurons as well as enhancing the magnitude of their excitatory synaptic inputs. In MECIIa, where we measured comparable sIPSCs and sEPSCs in APP^SAA^ vs. WT mice, effects of amyloid on the synaptic inputs of ECIIa neurons might be more modest. Since we did not find any differences in the overall plaque density between MEC and LEC at the age we recorded (Supplementary figure 1), our data suggest that ECIIa neurons and the local network around them react differently to plaques.

### Morphology of ECIIa neurons: amyloid-mediated morphological remodeling in LEC exclusively

In addition to stellate and fan cells, the two main cell types of ECIIa, other morphologically defined neurons have been described in ECIIa, namely horizontal tripolar and multiform cells, whose molecular and physiological identities remain relatively unexplored (Canto and Witter, 2012; Fuchs et al., 2016). To test whether our electrophysiological analysis of ECIIa is driven by properties of stellate and fan cells, we were able to successfully reconstruct a subset of cells and analyze their morphology. Our analyses revealed that, consistent with the literature: stellate cells are the main cell type in MEC (83.1 % of MECIIa cells) and fan cells in LEC (72.4 % of LECIIa cells). The other categories were a minority of cells in MEC (horizontal tripolar, 15.5 % of MECIIa cells) and in LEC (multiform cells, 25.9 % of LECIIa cells) (Figure 3a and supplementary figure 3). Except for one fan cell in MEC, and one horizontal tripolar cell in LEC, there was remarkable segregation between the cell types of the two regions. Representative reconstructions of soma and dendritic arbors of the different morphological types are shown in Figure 3b and Extended Data1. We then went on to compare morphological features of all neurons. To compare the spatial distribution of dendritic arbors for all morphological types, we evaluated the length of dendrites present in all angular bins. Figure 3c shows average polar histograms for each morphological type. While dendrites were found in most angular segments in stellate cells, most of them were concentrated at a 60 degree angle around the soma-pia polar axis. We calculated the ratio of dendritic length beneath vs. above the soma. Unsurprisingly, since the presence of dendrites beneath the soma is a defining feature of stellate cells, this ratio significantly differed between stellate and fan cells (Figure 3f) as well as between stellate and horizontal tripolar cells (supplementary figure 3r). More interesting perhaps, was the range among stellate cells for this ratio, with certain cells on par with fan cells while others had more dendrites beneath than above their soma.

Very little is known about the relative anatomical distribution of horizontal tripolar vs. stellate cells in MEC and multiform vs. fan cells in LEC. Registration of all recorded cells along the common coordinate framework allowed us to map morphological types in a 3D mouse brain model. This revealed that while stellate cells can be found across the MEC, horizontal tripolar cells are localized in the lateral-most region of the MEC. On the contrary, fan and multiform cells are intermingled across the LEC (Figure 3d and supplementary figure 3b). Due to the low number of horizontal tripolar and multiform cells sampled (horizontal tripolar WT: n=6, horizontal tripolar APP^SAA^: n=5, multiform WT: n=7, multiform APP^SAA^: n=9), we focused our main morphological analyses on stellate and fan cells, the main cell-types of MEC and LEC, respectively. However, extended analyses for all morphological types can be found in supplementary figure 3c-y. The total dendritic length, complexity, the number of branch points and the convex hull (the total volume occupied by the dendritic arbor) were not different between stellate and fan cells (Figure 3h-k). However, Sholl analyses revealed quantitative differences in dendritic topology between stellate and fan cells, with a shifted distribution of dendritic area in relationship with distance to soma: for stellate cells, we found that the majority of their dendritic area is located within 20 to 100 μm from the soma. By contrast, for fan cells most of their dendritic area lies between 60 to 140μm from the soma (Figure 3e left). Similarly, fan cells also exhibited a rightward skewed distribution for the number of intersections as a function of distance to soma (Figure 3e right). Overall these results show that the dendritic arbor of fan cells, comparable to the one of stellate cells in its overall dimensions, extends in a narrower direction, but on average further away from the soma, making them potentially able to receive a greater diversity of inputs. In LEC, distal dendrites of fan cells extend into layer I, where afferents from olfactory and cortical association areas terminate, while more proximal dendrites receive inputs within deeper portions of the superficial layers, probably from local neurons like PV interneurons or translaminar excitatory neurons (Canto et al., 2008; Witter et al., 2017). Thus, the elongated dendritic geometry of fan cells may allow individual neurons to integrate inputs distributed across multiple laminar and spatial domains, potentially increasing the diversity of afferent information converging onto a single cell.

We then investigated if dendritic morphology was affected in APP^SAA^ mice. We found very similar dendritic polarity distributions for stellate cells of APP^SAA^ and WT mice. On the other hand, dendritic polarity was different in fan cells in APP^SAA^ mice (Supplementary Figure 3a), where dendrites tended to extend towards the pia at more acute angles than in WT mice. Sholl analyses revealed, again, differences in dendritic topology between APP^SAA^ and WT fan cells but no differences in stellate cells. We indeed found a significantly reduced dendritic area between 30-70μm from the soma in APP^SAA^ compared to WT fan cells (Figure 3e left). The convex hull was significantly elevated in APP^SAA^ fan cells but no other dendritic measurement was affected. Overall our data show that stellate cells were not affected by amyloid accumulation at the morphological level, whereas we evidenced remodeling of the dendritic arbor of fan cells in the presence of amyloid.

Last, we found no effect of sex on morphological measurements (Supplementary Table 3).

We then compared the electrophysiological properties of morphologically classified stellate and fan cells and found that they align well with those of all MEC and LEC neurons (unclassified by morphology) respectively (shown in Figure 2) consistent with the fact that they are the main cell types of the two regions (Supplementary figure 3c-t). Since we have morphological and transcriptomic information only for a subset of ECIIa neurons recorded, we consequently chose to perform the rest of our analyses on non-morphologically classified LECIIa vs. MECIIa neurons.

### The rostro-caudal position along the rhinal fissure is a strong determinant of function

Electrical and morphological properties of a neuron are obviously not functioning independently of one another. We thus sought to evaluate if these properties are coordinately regulated, if this coordination is different between LECIIa and MECIIa and if the presence of amyloid disrupts this co-regulation. We performed Spearman correlations between electrophysiological and morphological measurements in each of our region and genotype groups (Figure 4a). We first found differences in the co-regulation of morphoelectrical properties in WT LECIIa vs. MECIIa neurons. In MECIIa neurons, we found strong correlations between most dendrite-related measurements and most intrinsic properties, as well as between intrinsic properties themselves. In particular, resonance frequency correlated with total dendritic length in addition to all other intrinsic properties. Indeed, resonance likely depends on coordinated regulation of intrinsic properties with dendritic arbor architecture, given that the dendritic distribution of HCN channels is a key determinant of resonance (Giocomo & Hasselmo, 2009). In LECIIa neurons, only the input resistance and firing frequency at low current step correlated with morphological measurements, and we found less widespread correlations between intrinsic properties. In both cases, all aspects of dendritic morphology were strongly co-regulated except for the ratio of dendrites below/above the soma. Overall, these observations add to the significant differences seen in the previous analyses between LECIIa and MECIIa neurons. This regional distinction became less clear in APP^SAA^ mice. In MECIIa neurons, we found significant correlations between synaptic inputs and intrinsic or morphological properties, which were not observed in WT neurons. In LECIIa neurons, the APP^SAA^ genotype caused a loss in the correlation between intrinsic properties like between tau and rheobase or firing frequency, as well as in the few correlations between synaptic inputs and intrinsic electrophysiological properties.

**Figure 4.**
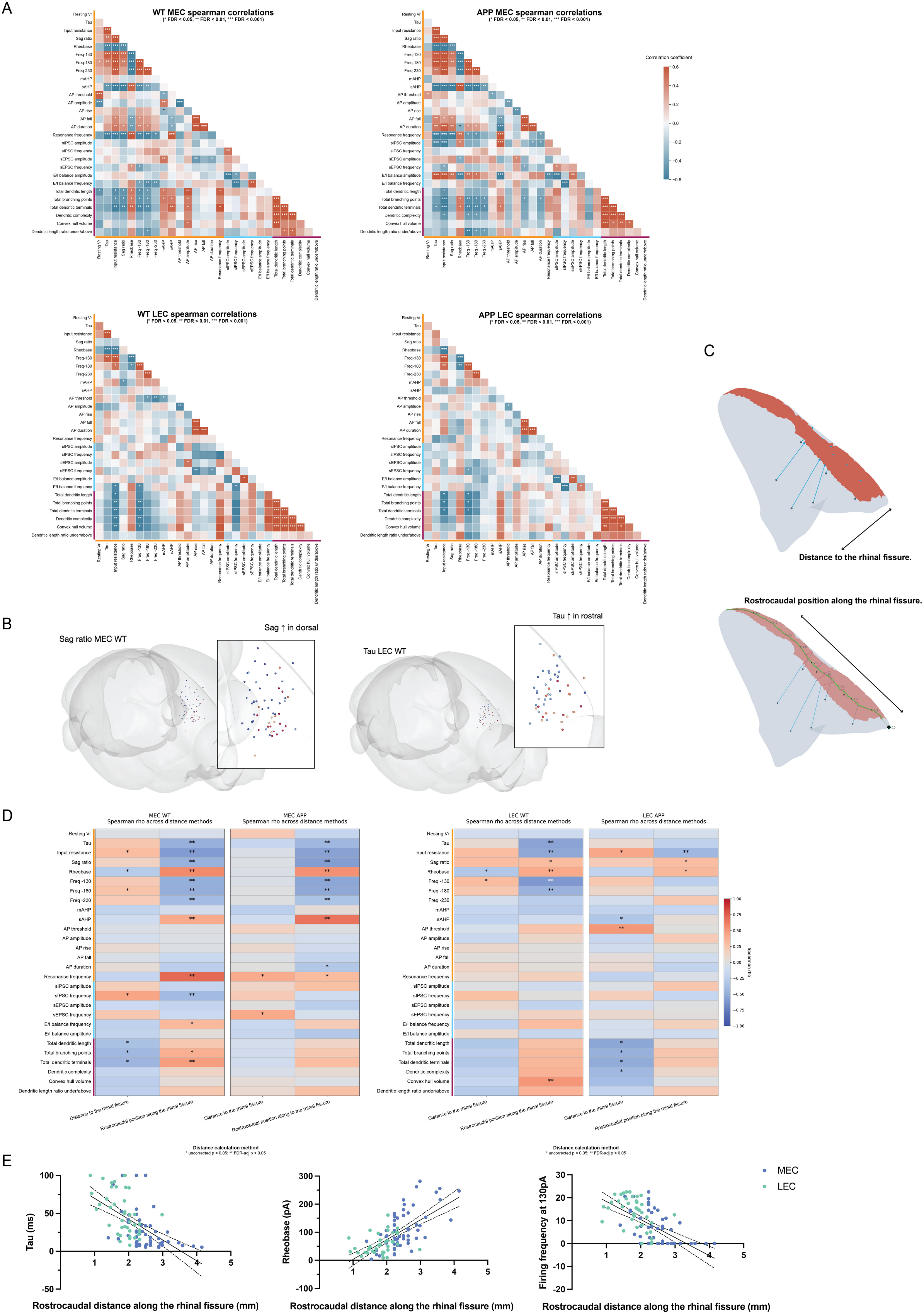
Correlations between morphoelectrical properties and with other anatomical axes. A) Cross-correlations between morpho-electrical variables in MEC (upper) and LEC (lower), WT (left) and APP (right) neurons. B) Examples of variables that have a strong correlation with other axes. Sag ratio in MEC WT (left) and tau in LEC WT (right). Individual cells are color-coded using normalized results, red meaning higher, gray mean and blue lower.C) Representative schematics with a subset of neurons to show how the distance to the rhinal fissure and rostro-caudal distance along the rhinal fissure were obtained. D) Pearson correlation results for morpho-electrical measurements in relationship with the euclidean distance to the rhinal fissure and the rostro-caudal position along the rhinal fissure. Orange, blue and purple delineate intrinsic, synaptic and morphological properties, respectively. E) Correlations between tau, rheobase and firing frequency at and the rostrocaudal distance to the rhinal fissure in WT. Linear regression: Tau *p*-value<0.001, r2=0.306; rheobase *p*-value<0.001, r2=0.430; and firing frequency at a current step of 130pA *p*-value<0.001, r2=0.345. MEC neurons in blue and LEC neurons in turquoise.

Some electrophysiological properties of ECIIa neurons have long been recognized to follow anatomical gradients. The sag and resonance frequency of MECIIa neurons were demonstrated to decrease along a cardinal dorsoventral axis (Giocomo & Hasselmo 2008). We indeed found that MECIIa cells with more ventral positions had lower sag (higher sag ratio) (Figure 4b). Examining LECIIa neurons we also found dorsoventral differences in electrophysiological measurements (e.g. time constant tau higher in the most ventral LECIIa neurons, Figure 4b). But it is unclear if this axis captures a cell’s rostrocaudal location or how close it is from the rhinal fissure, two coordinate systems that covary with the dorsoventral axis. Because these two systems are aligned with the anatomical structure of EC, they would be more easily translatable to humans. Using our registration of each slice to the reference atlas, we can precisely locate every cell within EC. We therefore systematically tested, in both regions and genotypes, the correlation of sag, resonance frequency, and other functional variables measured with a cell’s dorsoventral position, with its orthogonal distance to the rhinal fissure, and with its rostrocaudal position along the rhinal fissure (Figure 4c, d). For both sag and resonance frequency, we found no correlation with the distance to the rhinal fissure but a strong correlation with the rostrocaudal position along the rhinal fissure. In MECIIa WT neurons, correlations with this distance measurement had slightly larger absolute rho values than with the dorsoventral position. For all properties tested, the rostrocaudal position aligned well with the dorsoventral position but always with slightly tighter correlations (Supplementary figure 4). We conclude that this axis is a major organizing axis within EC, which can capture the MEC vs. LEC identity (MEC and LEC occupy two opposite halves along this axis), and clearly corresponds to the anterior-posterior axis in human and primate (Witter et al., 2017; Ohara et al., 2021; Morello-Megias et al., 2026).

Many intrinsic properties were correlated with this rostrocaudal axis in both MECIIa and LECIIa neurons. For instance, tau, input resistance and firing frequencies were all greater and rheobase smaller in the rostral ends of both MECIIa and LECIIa. In MECIIa neurons, we additionally found that sIPSC frequency was lower and the number of dendritic terminals higher rostrally, whereas the convex hull volume was greater in caudal than rostral LECIIa (Figure 4d). Overall we also noted when plotting some intrinsic properties like rheobase for all ECIIa neurons against the rostrocaudal position, we found that rheobase was increasing gradually from rostral to caudal positions rather than presenting a step-wise increase from LECIIa to MECIIa neurons (Figure 4e). On the other hand, no functional property correlated with the distance to the rhinal fissure in LECIIa or MECIIa (only few weak correlations with nominal p-value < 0.05 were observed), highlighting that, at baseline, heterogeneity was weaker along this axis.

Strikingly, in APP^SAA^ mice, the presence of amyloid appeared to significantly perturb the rostrocaudal organization of EC function. In MEC, the rostrocaudal organization of intrinsic properties was largely untouched, except for a decrease in the strength of the correlation for the resonance frequency. Yet the gradients of inhibitory inputs and of morphology disappeared. In LECIIa, the rostrocaudal gradients for intrinsic properties were more affected than in the MECIIa with the tau and firing frequency gradients disappearing in APP^SAA^ mice. There was also no gradient of convex hull in the presence of amyloid (Figure 4d). While most gradients orthogonal to the rhinal fissure in WT mice were weaker and did not withstand multiple testing corrections, we noticed a shift in the nominally significant gradients in amyloid mice: in MECIIa, weak gradients of intrinsic properties vanished in LECIIa and MECIIa, and MECIIa neurons also lost synaptic and morphological gradients. In contrast new gradients formed: for resonance frequency (in addition to the rostrocaudal one) and excitatory inputs for MECIIa, and for intrinsic and morphological properties in LECIIa neurons. A new strong gradient appeared for the AP threshold in LECIIa neurons, which did not exist in WT mice.

To rule out the possibility that changes in anatomical-functional gradients between genotypes could be driven by sampling discrepancies, we subsampled LEC and MEC cell sets in an unbiased way, to obtain cell sets with equivalent distributions and medians in WT vs. APP^SAA^ mice along one or the other axis. We then tested correlations again and found very similar correlations, indicating that we reveal true effects of amyloid (Supplementary figure 4b-e).

Because we had found a significant change in rheobase and AP threshold in MECIIa and LECIIa neurons of APP^SAA^ mice respectively and because the corresponding gradients orthogonal to the rhinal fissure appeared shifted in APP^SAA^, we tested if amyloid was affecting excitability differently for neurons near or far from the rhinal fissure. Plots showing rheobase in MECIIa and AP threshold in LECIIa as a function of distance to the fissure suggested that the effect was mainly on neurons closest to the fissure. We binned neurons from the half of the EC nearer vs. further from the fissure and found that indeed, rheobase and AP threshold were not changed in neurons furthest from the fissure while they were significantly changed in the neurons closest to the fissure (Supplementary figure 4d,e).

Collectively, these results indicate that, beyond the mere dorsoventral gradient found with sag and resonance in MECIIa, it is the entire ECIIa that is functionally structured along anatomical axes, mainly a rostrocaudal axis along the rhinal fissure. In addition, the genotype causes an anatomical-functional reorganization of the region. Homeostatic mechanisms might limit these effects, at least at these early stages, but at the expense of the proper relationship between functional domains, and between function and anatomy. Excitingly, the change in neuronal excitability we had observed in both MECIIa and LECIIa neurons appears to occur in neurons closest to the rhinal fissure, in line with the greater level of tau pathology seen close to the rhinal/collateral sulcus in human EC (Braak and Braak, 1995; Llamas-Rodriguez et al., 2021).

### Differential gene expression in ECII and candidate genes underlying morpho-electrical properties and its changes in early amyloidosis

To investigate gene expression programs linked to the morphoelectrical properties of ECIIa neurons, we set out to molecularly profile each neuron after electrophysiological recording. Harvesting the nucleus rather than the entire cell is essential to preserve *post hoc* morphology. We successfully performed RNA-sequencing on nuclei from 101 individual recorded neurons. We first performed differential gene expression analysis between all LECIIa and MECIIa neurons and found *Erbb4* and *Lef1* significantly enriched in LEC and MEC neurons, respectively (Figure 5a; all differential gene expression analyses, together with cell numbers are found in Supplementary Table 4), which we previously demonstrated to be markers of MECIIa and LECIIa, respectively (Morello-Megias et al., 2026). To more systematically verify that differences between LECIIa and MECIIa neurons captured with patch-seq were consistent with our previous annotated single-nucleus RNAseq dataset, we performed LECIIa vs. MECIIa pseudobulk differential gene expression analysis for the single-nucleus RNAseq data. For genes differentially expressed in both datasets (nominal *p*-value < 0.05), we compared LEC vs. MEC expression fold change ranks (Supplementary figure 5c). We found a significant correlation between the two techniques (Spearman correlation: r = 0.65; *p*-value = 4 x 10^-46^). Next, we performed differential gene expression analysis between WT and APP nuclei (Figure 5a) and found 8 genes upregulated and 36 genes downregulated in APP vs. WT mice. Many of the differentially expressed genes also trended towards differential expression in either region individually, although the region-specific comparisons were underpowered and yielded only few significant genes after multiple testing correction, suggesting some degree of conservation in the transcriptional responses to amyloid accumulation.

**Figure 5.**
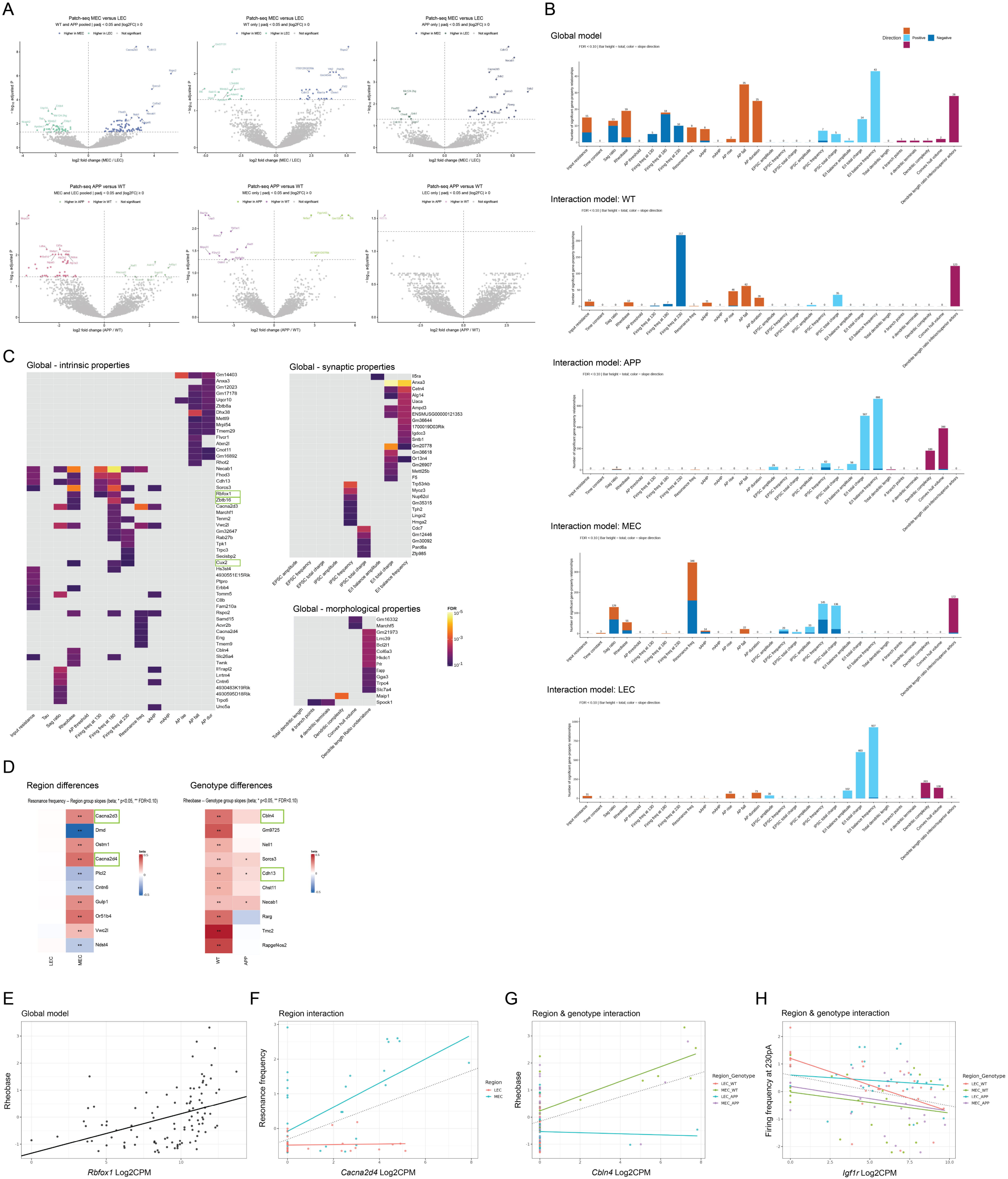
Differentially expressed genes in EC subregions in control and in the context of amyloid beta. A) Volcano plots of differentially expressed genes in region (above) and genotype (below). B) Number of genes (Log2CPM) correlated with morpho-electrical variables based on *p*-value using the global model, and the interaction model in WT, in APP, in MEC and in LEC. We color-coded the bars to show the inverse (dark blue) and direct (orange, light blue and purple for intrinsic, synaptic and morphological properties, respectively) correlations. C) Top 10 genes with lowest FDR in the global model for intrinsic, synaptic and morphological properties (up to 10 genes are shown for each property; genes with FDR > 0.1 are not shown). Heatmap color-coded based on FDR. D) Top 10 genes with lowest FDR in individual groups: resonance frequency for LEC/MEC on the left; rheobase for WT/APP on the right. Heatmaps color-coded based on beta coefficient in each group. E) Global model for *Rbfox1* and rheobase. FDR = 0.037, beta = 0.145. F) Region interaction model for *Cacna2d4* and resonance frequency. MEC slope: FDR = 0.0007, beta = 0.347. LEC slope: FDR = 0.999, beta = 0.007. G) Region and genotype interaction model for *Cbln4* and rheobase. MEC WT slope: FDR = 0.084, beta = 0.271. LEC APP slope: FDR = 0.999, beta = -0.020. H) Region and genotype interaction model for *Igf1r* and firing frequency at 230pA. MEC WT slope: FDR = 0.782, beta = -0.076. LEC WT slope: FDR = 0.039, beta = -0.193. MEC APP slope: FDR = 0.999, beta = -0.090. LEC APP slope: FDR = 0.999, beta = -0.038.

Gene set enrichment analysis of these genes showed that the oxidative phosphorylation (adjusted *p*-value = 5.0 x 10^-3^, normalized enrichment score = -1.97) and structural constituent of ribosome (FDR = 7.3 x 10^-4^, normalized enrichment score = -2.11) gene ontologies were significantly downregulated (Supplementary Table 4). We also note that the *eiF5* gene, which was recently found to regulate axonal translation (Piol et al., 2025) was significantly downregulated. The changes in metabolic and ribosome genes seemed driven by MECIIa neurons as the two above ontologies were found in MECIIa APP vs. WT neurons but not in LECIIa. However eiF5 showed a downregulation trend both in LECIIa and MECIIa neurons of APP^SAA^ mice. The downregulation of oxidative phosphorylation genes in APP^SAA^ mice can seem counterintuitive since the electrophysiological analysis indicated increased neuronal excitability. But the downregulated genes might represent a compensatory decrease in activity of the axonal compartment and neurotransmitter release, a process shown to be the primary source of activity-dependent metabolic demand of the cell (Rangaraju et al., 2014). Last, *Erbb4* itself, the marker of LECIIa neurons and a regulator of intrinsic neuronal excitability (Lee et al., 2026) was downregulated, also a possible homeostatic change caused by an increase in ECIIa excitability.

Because we collected both transcriptomic and morphoelectrical information from individual neurons we can search for gene expression patterns that correlate with function across our dataset. For that purpose, we modeled each morphoelectrical property as a function of individual gene expression, region, and genotype using a gene-by-gene generalized linear mixed model approach, testing both additive and interaction effects. We show in Figure 5b the number of genes with significant main effect on each morphoelectrical property, across all cells, and within our different cell groups (all cells, WT MEC, WT LEC, APP MEC, APP LEC).

We first analyzed genes with global correlation with any morpho-electrical property across region and genotype (the results of all gene-property relationships in the various models we tested are compiled in Supplementary Table 5). We show in Figure 5c the top 10 genes for each property. In particular, we sought to identify molecular underpinnings for the robust gradient in intrinsic properties found in MECIIa and LECIIa neurons. Surprisingly, we did not find a significant correlation for the most obvious gene-property pairs, for instance, between sag ratio and levels of *Hcn1*, one of the main known contributors to the Ih current that underlies the sag (Giocomo & Hasselmo, 2009), either across all cells, or after having controlled for region of origin. With patch-seq we only measure transcription levels in the nucleus, and these genes are likely heavily regulated at the post-transcriptional level. Furthermore, the subtle electrophysiological differences between neurons in our relatively homogeneous ECIIa population might not be driven directly by expression of these effector genes, rather by regulators of the effector. This was exemplified by three of the 14 genes with expression significantly correlated with rheobase across the dataset (at an FDR < 0.1): the splice factor *Rbfox1* and the transcription factors *Cux2* and *Zbtb16* (respective beta coefficients of 0.15, 0.14 and 0.12). *Rbfox1* was previously shown to be a regulator of neuronal excitability based on work with *Rbfox1* knockout mice (Gehman et al, Nature Genetics, 2011) and *Cux2* knockout mice display increased susceptibility to seizures (Suzuki et al., 2022), but levels of neither of these genes were ever shown to fine tune excitability across neurons. The three genes also correlated significantly with firing frequency (at the 180 pA current step, *Rbfox1* : *p*-value=0.000006, beta=-0.154; *Cux2* : *p*-value=0.00004, beta=-0.147; *Zbtb16* : *p*-value=8.9e-7 beta=-0.140) with input resistance (*Rbfox1*: *p*-value=0.003, beta=-0.104; *Cux2*: *p*-value=0.010, beta=-0.097; *Zbtb16*: *p*-value=0.0004, beta=-0.103) and resonance frequency (*Cux2*: *p*-value=0.030, beta=0.097, *Zbtb16*: *p*-value=0.0004 beta=0.120), suggesting that these genes might help define intrinsic properties of ECIIa neurons. To investigate whether they might contribute to the anatomical organization of these properties, we tested if their expression correlated with their rostrocaudal position across the entire dataset. We found a significant global correlation of *Zbtb16* (p-value = 0.001) and suggestive ones (*p*-value = 0.05 and 0.06 respectively) for *Rbfox1* and *Cux2* with the rostrocaudal position along the rhinal fissure. Nevertheless the three genes present clear rostrocaudal gradients of expression as indicated by Allen Institute ABC atlas data (Supplementary figure 6a), which is harder to capture with the inherently noisy transcriptomics and positional measurements.

We previously found that *Rbfox1* was the gene most impoverished in ECIIa neurons compared to 6 other types of long-range excitatory neurons from hippocampus and neocortex (Roussarie et al., 2020 and alz.princeton.edu), and it is also lowest in ECIIa compared to other excitatory neurons of the region (Morello-Megias et al., 2026). *Zbtb16* and *Cux2* are also low in ECIIa neurons (Roussarie et al., 2020, <u>alz.princeton.edu</u>, supplementary figure 6). Within ECIIa neurons, all three genes are significantly lower in LECIIa than in MECIIa neurons, so one can hypothesize that they contribute to the differences in rheobase measured observed between LECIIa and MECIIa neurons. Nevertheless, the correlation between rheobase and expression of the three genes remained significant after controlling for region (*p*-value = 0.003 for *Rbfox1*, 0.03 for *Zbtb16*, 0.005 for *Cux2*), so they probably contribute to setting rheobase across all ECIIa (Figure 5e and supplementary figure 6b).

To explore candidate genes linked with regional or genotype differences, we added a region or genotype interaction term to our model (Supplementary Table 5). With the region interaction term, we focused on properties that significantly differed between LECIIa and MECIIa neurons, and searched for genes significantly correlated only in one of the regions (Figure 5d). For instance, for resonance frequency, which was significantly higher in MECIIa than LECIIa cells, we found two accessory calcium channel subunits (encoded by *Cacna2d3* and *Cacna2d4*) that strongly correlated with resonance in MECIIa but not LECIIa (Figure 5d). There is no evidence that these subunits regulate t-type Ca2+ channels that participate in resonance (Dolphin, 2013, 2016) so additional work will be needed to examine if they indeed contribute to the regulation of the resonance frequency. Interestingly, *Cacna2d3* is highly enriched in MECIIa neurons (Morello-Megias et al., 2026); *Cacna2d4* is not but its correlation with resonance frequency is dramatically different between subregions (Figure 5f).

We then searched for genes top correlated with rheobase in either WT or APP^SAA^ mice (Figure 5d). For a number of these, correlation nearly disappeared in the context of amyloid. Among these genes, *Cbln4* levels correlated with rheobase only in WT (Figure 5g), and *Cdh13* had greatly reduced correlation with rheobase in APP^SAA^ mice. Cerebellin 4, the product of this *Cbln4* gene is a secreted synaptic organizer that regulates inhibitory synapse formation onto excitatory neurons, in particular inhibitory synapse from somatostatin interneurons (Mathieu et al., 2026). Similarly, *Cdh13* also cell-automously regulates perisomatic inhibition (Mathieu et al., 2026; Jezequel et al., 2025). In APP^SAA^ mice, amyloid might affect certain interneuron types, and render inhibitory signals from MECIIa neurons like *Cbln4* and *Cdh13* inoperative, effectively disrupting the correlation between their levels and rheobase.

Last, in order to start understanding changes undergone by LECIIa neurons in APP^SAA^ mice, we explored genes with highest correlation to the firing frequency at the 230 pA current step (a measure significantly higher in APP^SAA^ mice). We found that levels of *Igf1r*, the gene coding for IGFR1, the receptor for insulin growth factor 1 (IGF1) is significantly anticorrelated with firing frequency in WT mice (Figure 5h). Negative regulation of firing frequency by IGF1 signaling was shown before (Ster et al., 2005), and *Igf1* was one of the top genes anticorrelated with firing frequency in a previous Patch-sequencing (Bomkamp et al., 2019) strengthening the relationship we find in LECIIa neurons. However, in APP^SAA^ mice, control of firing frequency by *Igf1r* levels was lost, leading to an increase in the firing frequency. This might be due to decrease in levels of IGF1 or a decrease in the activity of the pathway downstream of the receptor. Considering the regulation of cellular metabolism by the pathway, this would be consistent with the decrease in expression of metabolism-linked genes we found in LECIIa neurons of APP^SAA^ mice.

## DISCUSSION

In this study, we perform a broad multimodal investigation of AD-vulnerable ECIIa neurons, both to map the baseline heterogeneity of the region, and to document the earliest effects of Aβ accumulation on ECIIa function, and evaluate how Aβ disrupts the complex organization of EC.

Prior literature indicates profound normative differences between MECIIa and LECIIa, suggesting very different types of information processing for these two parallel streams that link higher-order association areas from the cortex with DG granule cells. Yet the regions were rarely assessed in parallel comparisons. Consistent with the main side-by-side study (Canto & Witter 2012 b), we found a more prominent sag and a higher rheobase in MECIIa, and found resonance almost exclusively in MECIIa neurons. In fact, Canto and Witter identified that the rostrocaudal axis was an important axis of heterogeneity, and that properties like sag ratio and resonance frequency significantly varied along this axis. Many studies on the EC have also demonstrated that the dorsoventral position could determine properties of MECIIa neurons, such as sag and resonance (Giocomo et al., 2007; Giocomo & Hasselmo 2008; Shay et al., 2012). Our registration of each cell in a 3D model of EC allowed us to compare various methods to locate a cell within EC. We find that the functional organization along the dorsoventral axis can be fully captured by the rostrocaudal axis as we calculate it here (by projecting each cell onto the rhinal fissure and measuring the distance of this projection to the rostral tip of the fissure). The dorsoventral axis is a cardinal coordinate system that does not follow any clear anatomical landmark, while the rostrocaudal axis is fully aligned with the rhinal fissure and thus easily translatable from one species to another. Indeed, there is broad consensus that the rostrocaudal position along the rhinal fissure in rodents is homologous to the antero-posterior position along the rhinal/collateral sulcus and evidence that anterior/posterior human EC is homologous to mouse LEC/MEC (Witter et al., 2017; Roussarie et al., 2020; Ohara et al., 2021; Franjic et al., 2022, Ralbovszki et al., 2026; Morello-Megias et al., 2026).

Both in MECIIa and LECIIa, we find strong correlations with the rostrocaudal axis for most intrinsic properties, with the position largely determining a cell’s properties as we showed in Figure 4d. On the other hand, except for the frequency of inhibitory currents and number of dendritic terminals in MECIIa neurons and the dendritic arbor volume in LECIIa neurons, synaptic inputs and morphological properties seemed much less determined by position, perhaps because they can be shaped by activity in a plastic manner. The gradual change in intrinsic electrophysiological properties seen along the rostrocaudal axis is at odds with abrupt boundaries between strictly defined discrete regions. Using single-nucleus RNAseq (Morello-Megias et al., 2026) we recently found that, at the molecular level as well, borders between EC subregions were gradual, in spite of the existence of distinct populations that cluster separately from one another. More research will be needed to understand the systems-level implication of the functional gradients, but one can speculate that it opens a multidimensional coding space with optimized capacity. For instance, the gradient of time constant tau in both LECIIa and MECIIa neurons will allow for integration of information over multiple timescales at different anatomical positions of EC (Garden et al., 2008).

Much less was known, though, about functional heterogeneity along another key axis in EC despite its strong relevance for AD: the position in relationship with the rhinal fissure. In AD, the proximity to the rhinal/collateral sulcus (i.e. the lateral edge of human EC) is probably the strongest determinant for NFT vulnerability among ECIIa neurons (Braak and Braak, 1995; Llamas-Rodriguez et al., 2021). We find less functional variance orthogonally to the rhinal fissure vs. along the rhinal fissure, although the smaller size of the EC along this axis combined with imprecision in position detection might make it harder to detect functional gradients. However, a different picture emerged in APP^SAA^ mice, where many gradients were conserved along the rhinal fissure, but the weaker gradients orthogonal to the rhinal fissure got remodeled. Two of the properties that significantly differed in APP^SAA^ vs. WT mice -rheobase in MECIIa, AP threshold in LECIIa- only differed for cells near the rhinal fissure but not cells away from the fissure, effectively replicating vulnerability differences seen in human. Future work will have to determine if there are differences in accumulation of Aβ near and far from the fissure, or if ECIIa neurons and their surroundings react differently to comparable levels of Aβ. Importantly, we chose a KI mouse model of amyloidosis to preserve all regulatory elements (transcriptional and post-transcriptional) that drive Aβ production in their endogenous state. Overexpression models use exogenous promoters that might lead to artificial regional differences in expression. In our mice, if there is a difference in amyloid accumulation near the rhinal fissure, it also has relevance to AD.

APP KI models have been used to study the EC before: Petrache et al., 2019 performed patch-clamp recordings in another APP KI model but targeted layer II/III pyramidal cells rather than ECIIa neurons, and Gonzalez et al., 2026 recorded from excitatory neurons of EC in APP^SAA^ mice without resolving laminar or subregional identity. The specific vulnerability of ECIIa neurons to physiological Aβ levels therefore remains uncharacterized. Strikingly, our in-depth analysis of layer IIa reveals cell-subtype specific effects. A consensus across cell types and animal models is an increase in neuronal excitability in the presence of Aβ. We found that this was the case, both in LECIIa and MECIIa neurons. Nevertheless, this was through different mechanisms in both regions: decrease in rheobase for MECIIa and decrease in AP threshold and increase in firing frequency and E/I amplitude ratio in LECIIa neurons. In both populations, we found overlapping transcriptional evidence for a decrease in metabolic activity, but also subregion-specific genes. Last, we found that the correlations between morphoelectrical properties that exist at baseline, and their organization along anatomical axes are fundamentally perturbed in both regions, but in slightly different ways: more conservation of the intrinsic properties gradient in MEC than in LEC but also creation of new gradients of synaptic inputs not found in LEC. Overall these results obtained in two very similar populations of neurons, highlight that amyloid can have universal as well as neuron-type specific effects, and that the focus on the most vulnerable neurons of the brain might bring insight that cannot be had by studying other neurons.

At this relatively early stage of amyloidosis only a restricted set of functional properties were affected. Analyzing correlations between properties and between position and properties revealed much broader changes at play. In line with a hypothesis formulated by Slutsky and colleagues (Styr and Slutsky, 2018; Frere and Slutsky, 2018), one can speculate that amyloid accumulation, by increasing the overall excitability of the hippocampal formation, causes homeostatic changes in ECIIa neurons to maintain the firing setpoint of the network. This is done by different mechanisms in LEC and MEC at different anatomical positions. It might eventually prevent the EC from maintaining the clockwork organization that guarantees the coding capabilities of the area. It might also “exhaust” the homeostatic capabilities of ECIIa and lead to more dramatic effects once additional perturbators like aging hit them. Because APP^SAA^ mice do not form NFTs or degenerate, it is hard to tell compensatory mechanisms that will maintain cellular function from pathological mechanisms that would lead to cell death. As such, we cannot confidently say, of LECIIa and MECIIa neurons, which ones are the most adversely affected, even though a larger set of LECIIa vs. MECIIa properties are significantly changed in APP^SAA^ mice. It is noteworthy, though, that the increase in EPSC amplitude and E/I amplitude ratio we found in LECIIa neurons is in line with past modeling data suggesting that runaway synaptic modifications could occur in entorhinal cortex neurons and be a significant contributor to neuropathological changes seen in AD (Hasselmo, 1994).

Two major questions remain to piece together the steps that lead to NFT formation in ECIIa neurons during preclinical stages of AD: 1. What are the targets of Aβ that increase excitability of EC and initiate homeostatic changes in ECIIa; and 2. How do these changes lead to tau pathology in MECIIa, the mouse homologue of human posterior ECIIa. For the former question, we find that both excitatory and inhibitory synaptic inputs of LECIIa neurons are changed in APP^SAA^ mice; and our transcriptomic analysis suggests that certain inhibitory neuron subtypes might lose responsiveness to signals from MECIIa neurons in APP^SAA^ (e.g. *Cbln4* and *Cdh13*). Large single-nucleus RNAseq on human *postmortem* tissue also point to the early degeneration of various inhibitory neuron subclasses, like SST interneurons (Travaglini et al, 2026), or disinhibitory VIP interneurons (Mathys et al, 2024). Single-nucleus RNAseq profiling could allow us, in future studies, to evaluate the contribution of interneuron degeneration to the phenotypes observed here. To begin answering the latter question, it is noteworthy that major transcriptional correlates of ECIIa neuron intrinsic properties in our dataset, first and foremost rheobase, are the *Rbfox1* and *Zbtb16* genes. *Rbfox1* is a significant genetic susceptibility factor in AD (Kunkle et al., 2021; Raghavan et al., 2020, Xicota et al., 2026) and, as a splice factor, its dysregulation could have broad changes in ECIIa neurons. Indeed, RBFOX1 regulates the alternative splicing of several genes involved in neuronal excitability, including *Cacna1d*, encoding the voltage-gated calcium channel CaV1.3, and *Kcnd3*, encoding the voltage-gated potassium channel Kv4.3 (Gehman et al., 2011). Altered splicing of these ion channels could consequently affect the intrinsic electrophysiological properties of ECIIa neurons, potentially contributing to their functional alterations in AD. ZBTB16 was also found to be a putative causal protein in AD in a recent genetics/proteomics study (Belbasis et al., 2025). An interesting feature of RBFOX1, ZBTB16 and CUX2 is that they are very broadly expressed and are involved in neuron differentiation (Jacko et al., 2018; Usui et al., 2021; Cubelos et al., 2010). The uniquely low expression in LECIIa and to some extent MECIIa might indicate that some ECIIa neurons are kept at a relatively immature and more excitable state, which could be advantageous for their plasticity potential, but could eventually become a liability. In our 4 month-old APP^SAA^ mice, the relatively mild amyloidosis does not appear to alter the relationship between these genes and intrinsic neuronal properties compared to WT mice. But it is possible that homeostatic changes initiated by ECIIa neurons at more advanced stages of amyloidosis would eventually perturb these genes. A limitation of our study is our focus on one time point, preventing us from obtaining longitudinal insight into pathological processes.

We will need to determine if the modulation of these genes and other potential fine tuners of morphoelectrical properties in ECIIa neurons impact tau biology but our approach already highlighted a number of genes significantly correlated with ECIIa function. Triangulating this data with genetic association with the disease, and with genes differentially expressed at preclinical stages of AD In human ECIIa, will yield mechanistic insight into NFT formation, and potential therapeutic targets to curtail the damaging effects of amyloid accumulation.

## Data Availability

The raw and processed sequence files generated in this manuscript are available at the gene expression omnibus (GEO) under accession number GSE359106.

## Conflict of interest

The authors declare no conflict of interest.

## Acknowledgments

This study was supported by NIA R21AG084041 and R01AG085444, Cure Alzheimer’s Fund and Alzheimer’s association AARGD-22-932597. AMM was supported by La Caixa foundation. We thank the Boston University Sequence Resource, for their help with RNAseq, Nicholas Crossland, Hans Gertje, Aoife O’Connell for their assistance with the PhenoImager, funded by NIH Award Number S10OD030269, Albit Caban for assistance with analyses, Chromewell Mojica and Lina Hinostroza for technical assistance.

## SUPPLEMENTARY FIGURE LEGENDS

**Supplementary figure 1. Amyloid beta quantification in APP^SAA^ mouse.** A-B) Representative image and bar plot show that MEC and LEC layer IIa contain similar amounts of amyloid plaques as quantified with MOAB. The area of plaques stained with MOAB are less than 1% in both regions. C) Bar plot of MEC vs LEC from dataset obtained by Sloan et al., 2026. * *p*-value < 0.05, ** *p*-value<0.01, *** *p*-value<0.001.

**Supplementary figure 2. Additional electrophysiological analyses in MEC and LEC.** A) Plot of medium AHP. B) Plot of slow AHP. C) Plot of action potential amplitude. D) Plot of action potential rise time. E) Plot of action potential fall time. F) Plot of action potential duration (left) and action potential frequency adaptation (right). G) Plot of sag amplitude. H) Correlation between sag ratio and input resistance. I) Correlation between resonance and sharpness. Vertical dotted lines mark theta range. Horizontal dotted line marks sharpness threshold at 1.2. J) Correlation between resonance and sag. Vertical dotted lines mark theta range. * *p*-value < 0.05, ** *p*-value<0.01, *** *p*-value<0.001.

**Supplementary figure 3. Electrophysiological and morphological properties analyzed by identified morphological type and genotype.** A) polar plots of identified morphological types in WT and APP. B) Location in 3D space of stellate (yellow), horizontal tripolar (blue), fan (magenta), and multiform cells (green). C) Plot of resting membrane potential. D) Plot of input resistance. E) Plot of tau. F) Plot of sag ratio. G) Plot of rheobase. H) Plot of resonance. I) Plot of EPSC amplitude. J) Plot of EPSC frequency. K) Plot of IPSC amplitude. L) Plot of IPSC frequency. M) Plot of E/I ratio amplitude. N) Plot of E/I ratio frequency. O) Plot of total dendritic terminals. P) Plot of total dendritic length. Q) Plot of total branch points. R) Plot of dendritic length ratio between the inferior and the superior arbors. S) Plot of dendritic complexity. T) Plot of convex hull. * *p*-value < 0.05, ** *p*-value <0.01, *** *p*-value <0.001.

**Supplementary figure 4. Correlations with other axes.** A) Pearson correlation results for morpho-electrical measurements in relationship with the dorsoventral axis, the distance to the rhinal fissure and the rostrocaudal position along the rhinal fissure. B) Pearson correlation results for morpho-electrical measurements in relationship with the distance to the rhinal fissure in the balanced vs not-balanced datasets. C) Pearson correlation results for morpho-electrical measurements in relationship with the rostrocaudal distance along the rhinal fissure in the balanced vs not-balanced datasets. Orange, blue and purple delineate intrinsic, synaptic and morphological properties, respectively. D) Left: Correlation between the rheobase and the distance to the rhinal fissure in the balanced dataset in MEC (top) and LEC (bottom). MEC WT R^2^=0.0861, MEC APP R2=0.00496, LEC WT R2=0.175, LEC APP R2=0.0591. Right: Plot of rheobase in cells located near vs. far of the rhinal fissure in MEC (top) and LEC (bottom). E) Left: Correlation between the AP threshold and the distance to the rhinal fissure in the balanced dataset in MEC (top) and LEC (bottom). MEC WT R^2^=0.0000529, MEC APP R^2^=0.0563, LEC WT R^2^=0.00312, LEC APP R^2^=0.164. Right: Plot of rheobase in cells located near vs. far of the rhinal fissure in MEC (top) and LEC (bottom).* *p*-value < 0.05, ** *p*-value <0.01, *** *p*-value <0.001.

**Supplementary figure 5. Validation of transcriptional data.** A) Equations of the linear regression models used in this work. (B) PCAs (upper) and scatter plots (lower) to show mitochondrial contamination and intron/exon ratio in our patch-sequencing samples (C) Volcano plot of differentially expressed genes between MEC and LEC in snRNAseq dataset colorcoded with patch-seq logFC values (left) and patch-seq dataset colorcoded with snRNAseq logFC values (right). (D) Heatmap of bonafide marker expression (*Map2*, *Rbfox3* and *Reln*) in our patch-seq neurons. Every column is a neuron.

**Supplementary figure 6. Functional & gene expression gradients for *Zbtb16*, *Cux2* and *Rbfox1*.** A) Expression level heatmaps for *Zbtb16*, *Rbfox1*, and *Cux2* within ECII neurons show rostrocaudal gradient of expression along the rhinal fissure (higher levels in caudal ECII, lower levels in rostral ECII). Images obtained from Allen Institute ABC atlas, with visualization of ECII neurons exclusively (supertypes 0042 L2/3 IT PIR-ENTl Glut_4, 0051 L2 IT ENT-po Glut_1, 0052 L2 IT ENT-po Glut_2, 0053 L2 IT ENT-po Glut_3, 0054 L2 IT ENT-po Glut_4, 0066 ENTmv-PA-COAp Glut_1, 0067 ENTmv-PA-COAp Glut_2, 0068 ENTmv-PA-COAp Glut_3). B) Global model of *Zbtb16* and *Cux2* with rheobase in our Patch-seq data. *Zbtb16* FDR=0.066, *p*-value=0.00005, beta=0.117; *Cux2* FDR=0.096, *p*-value=0.0001, beta=0.141.

## SUPPLEMENTARY TABLES

**Supplementary Table 1.** List of cells recorded with their electrophysiological properties, and for some, their morphological properties, their spatial information and the name of the corresponding sequenced library.

**Supplementary Table 2.** Statistical results for the analysis of morpho-electrical properties.

**Supplementary Table 3.** Statistical results for the analysis of the sex effects.

**Supplementary Table 4.** Differential gene expression results.

**Supplementary Table 5.** Statistical results for generalized linear mixed models for all morpho-electrical properties.

## EXTENDED DATA

**Extended Data 1: Morphological reconstructions of recorded neurons.** Yellow: soma. Blue: dendritic arbor.

**Extended Data 2: Dorsoventral distance calculation.**

**Extended Data 3: Rostrocaudal distance calculation along the rhinal fissure. Extended Data 4: Distance to the rhinal fissure calculation.**

## Notes

### Competing Interest Statement

The authors have declared no competing interest.

