## Supplementary figures and images for "Spatially-resolved multimodal profiling of entorhinal cortex layer IIa neurons in health and early amyloidosis"

### Extended Data 1

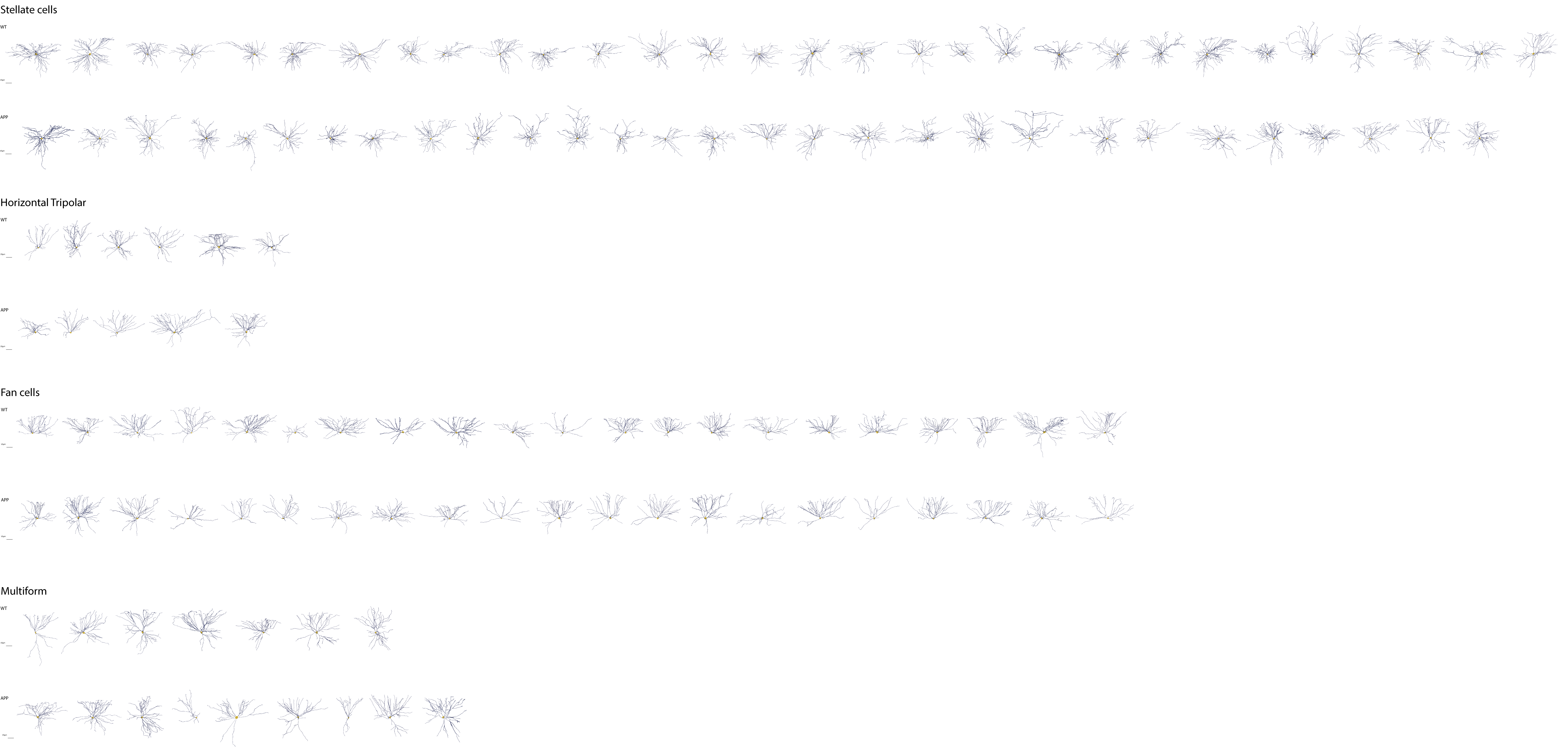

### Supplementary Figure 1

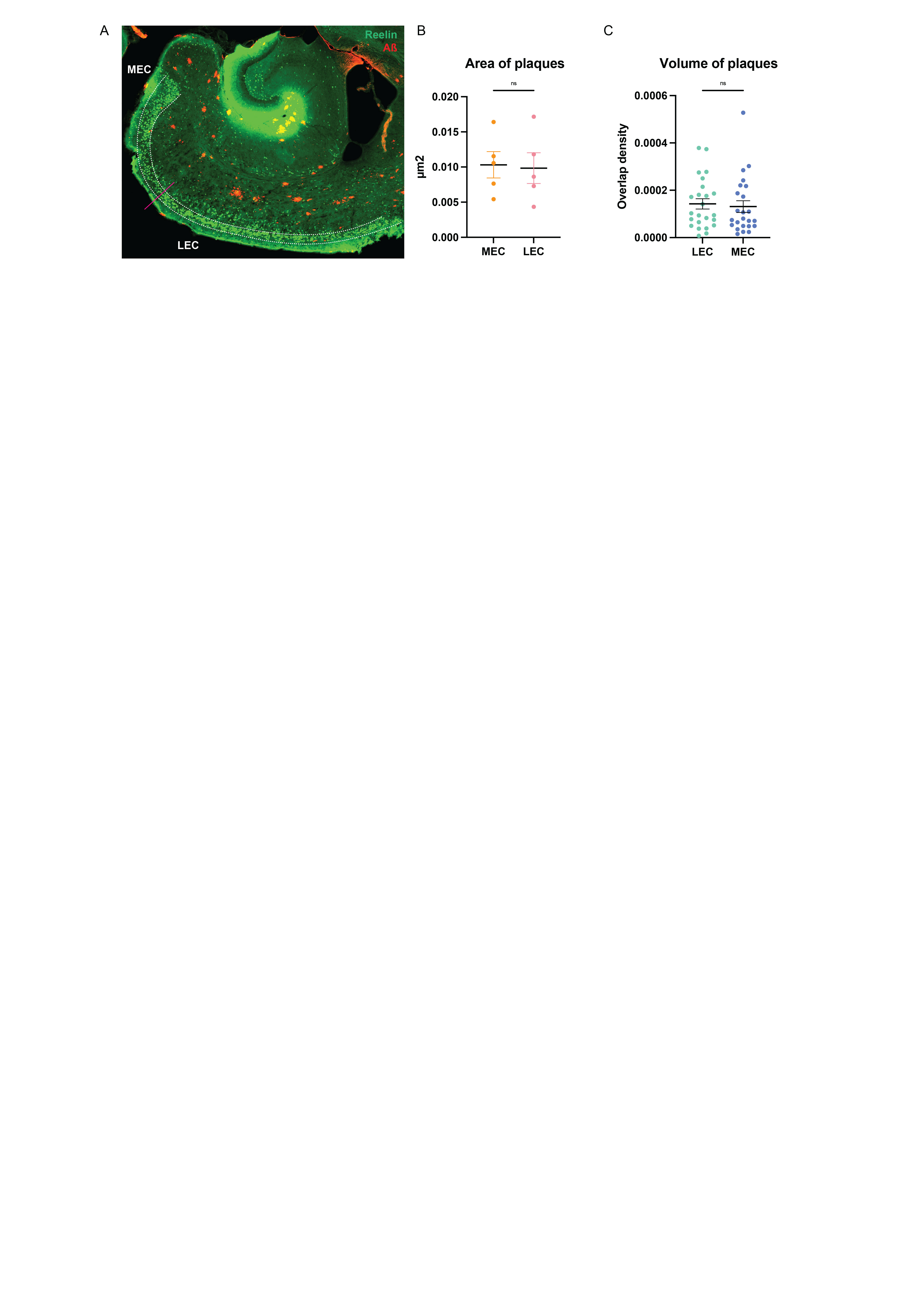

### Supplementary Figure 2

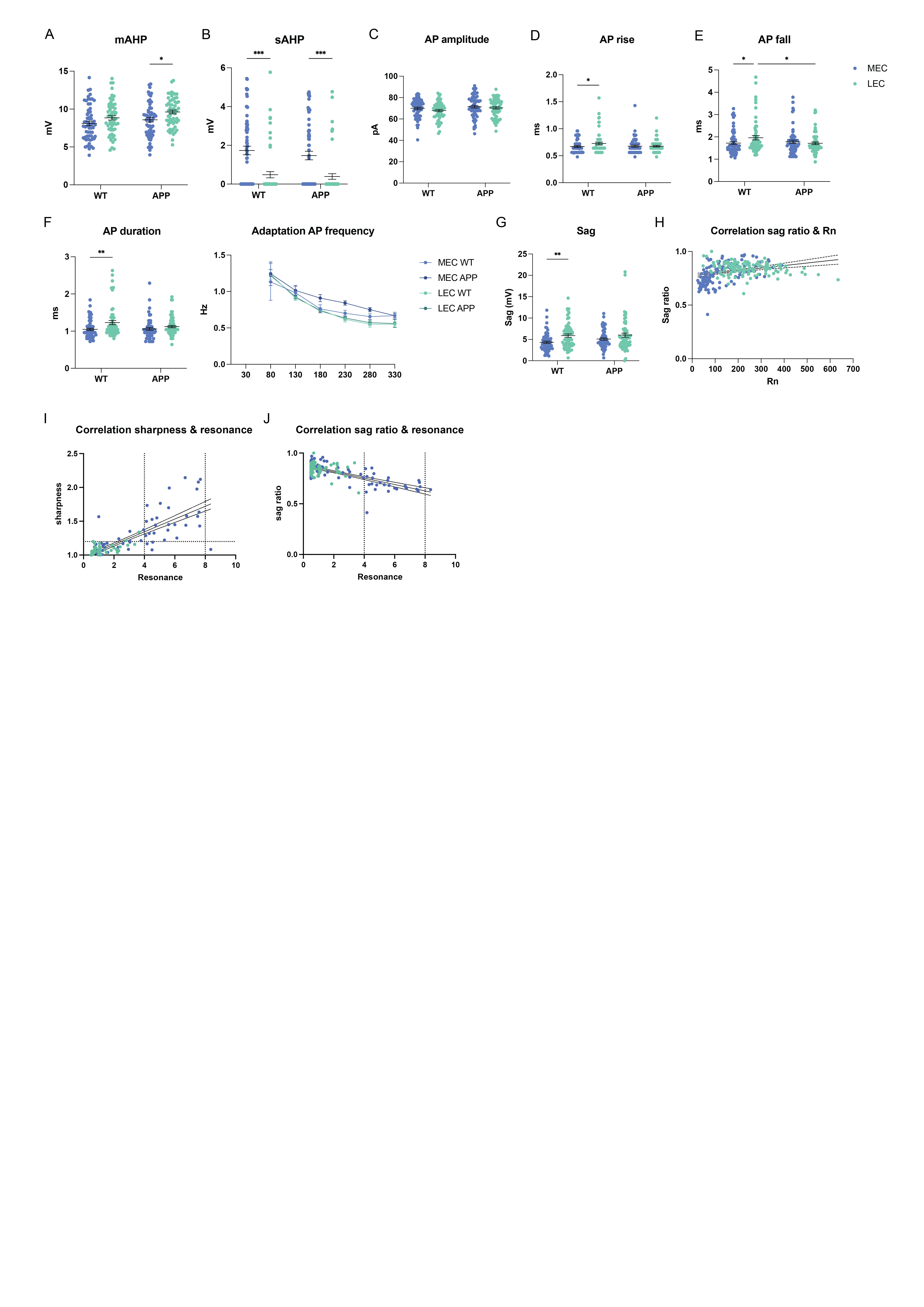

### Supplementary Figure 3

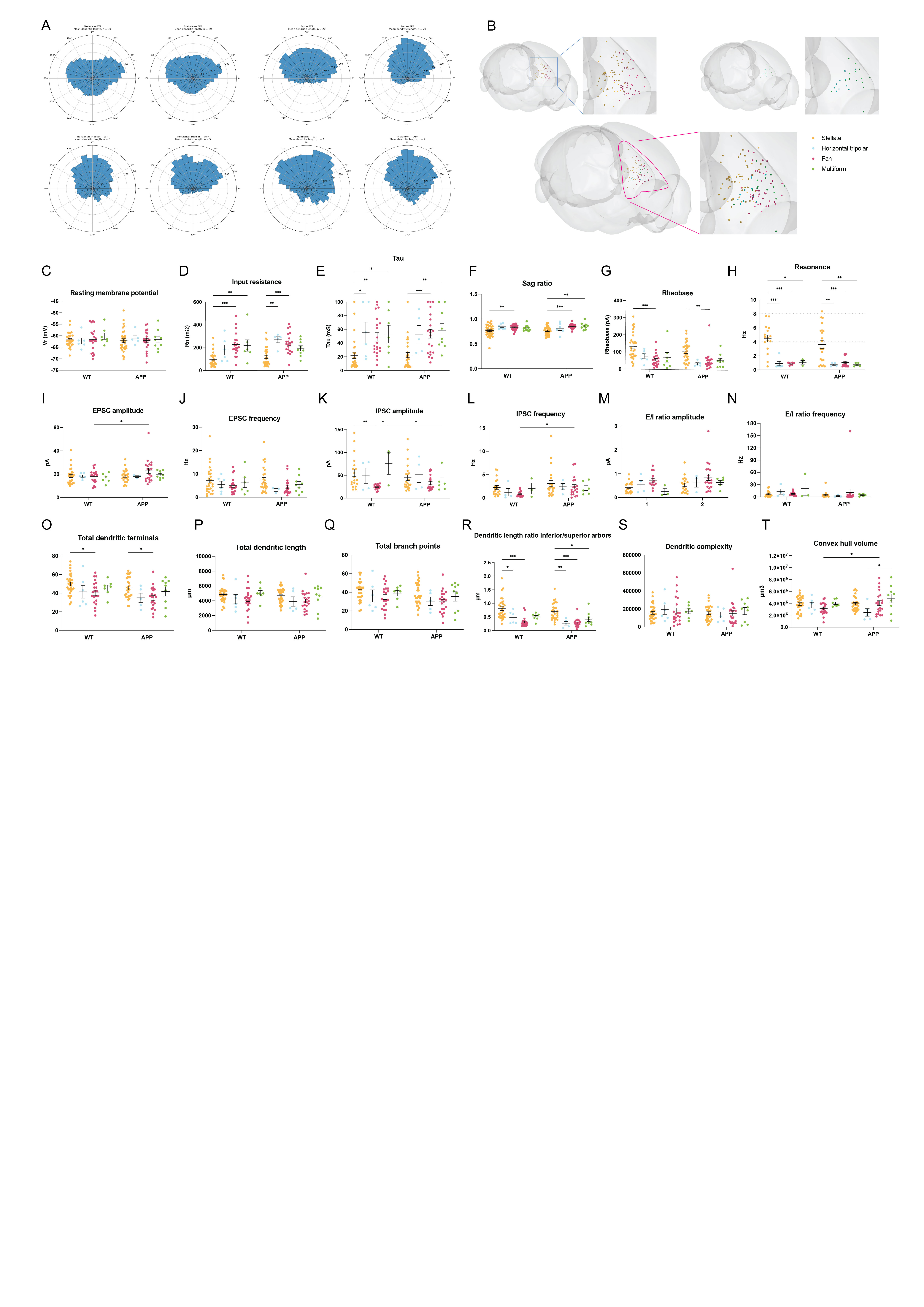

### Supplementary Figure 4

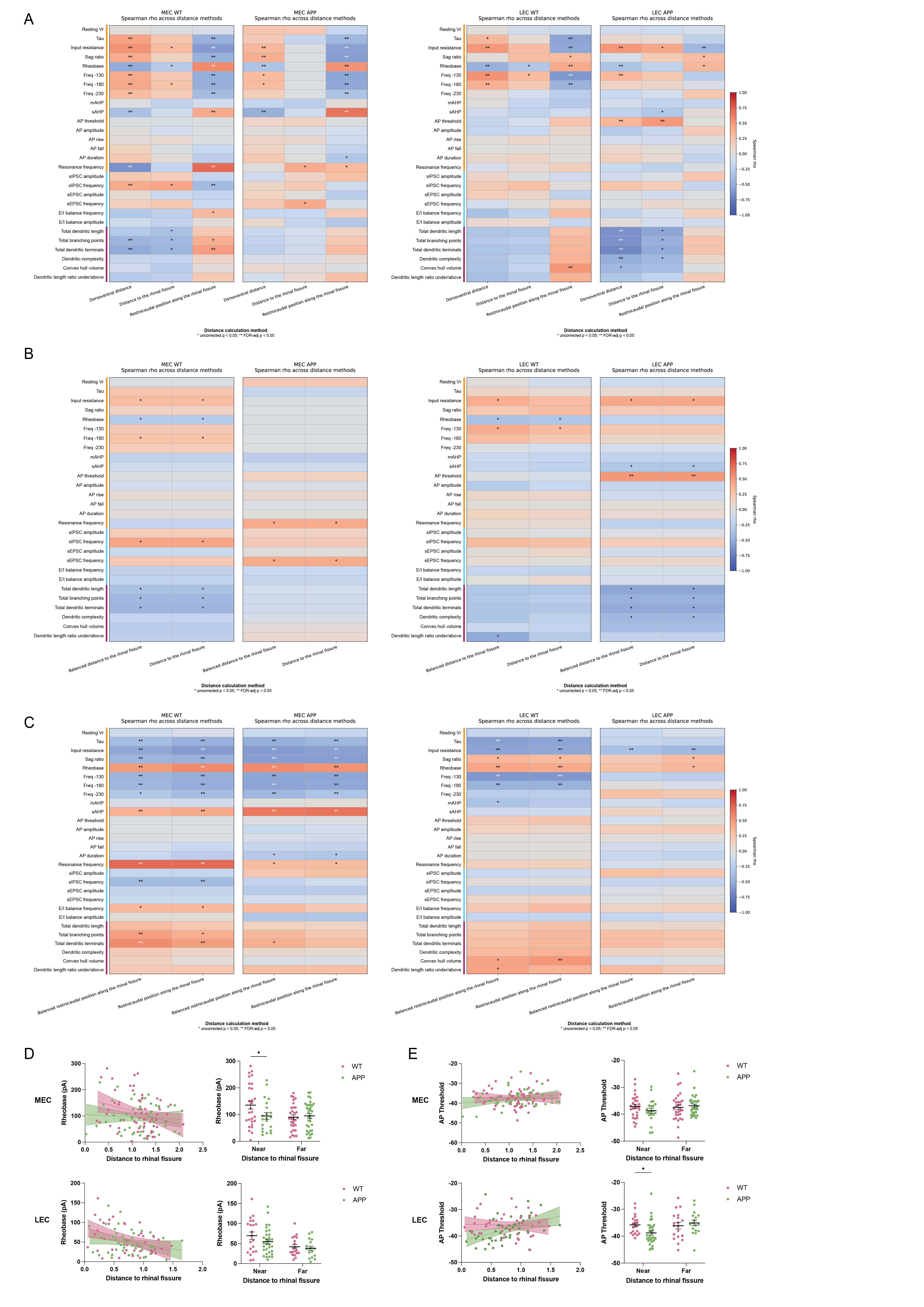

### Supplementary Figure 5

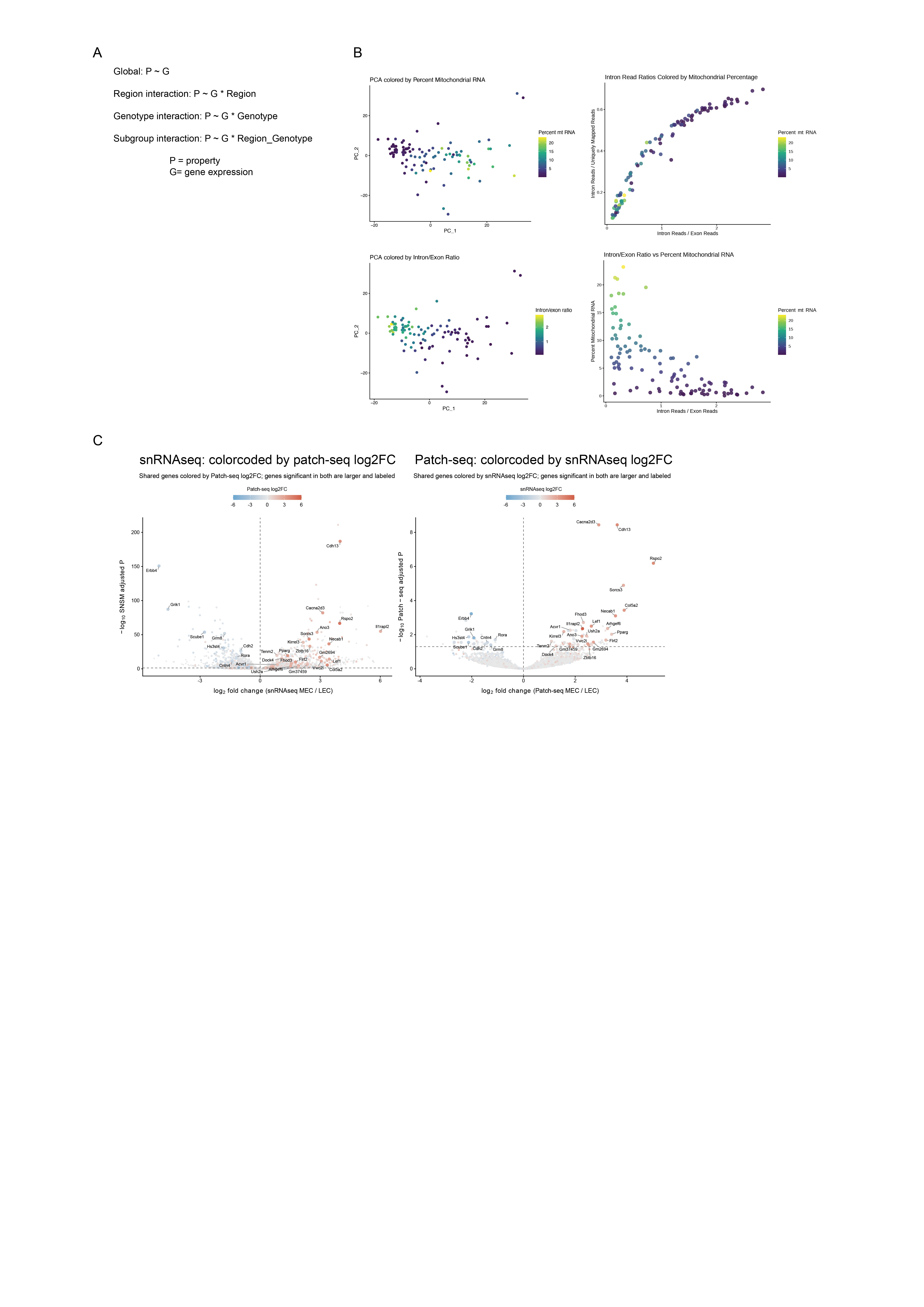

### Supplementary Figure 6

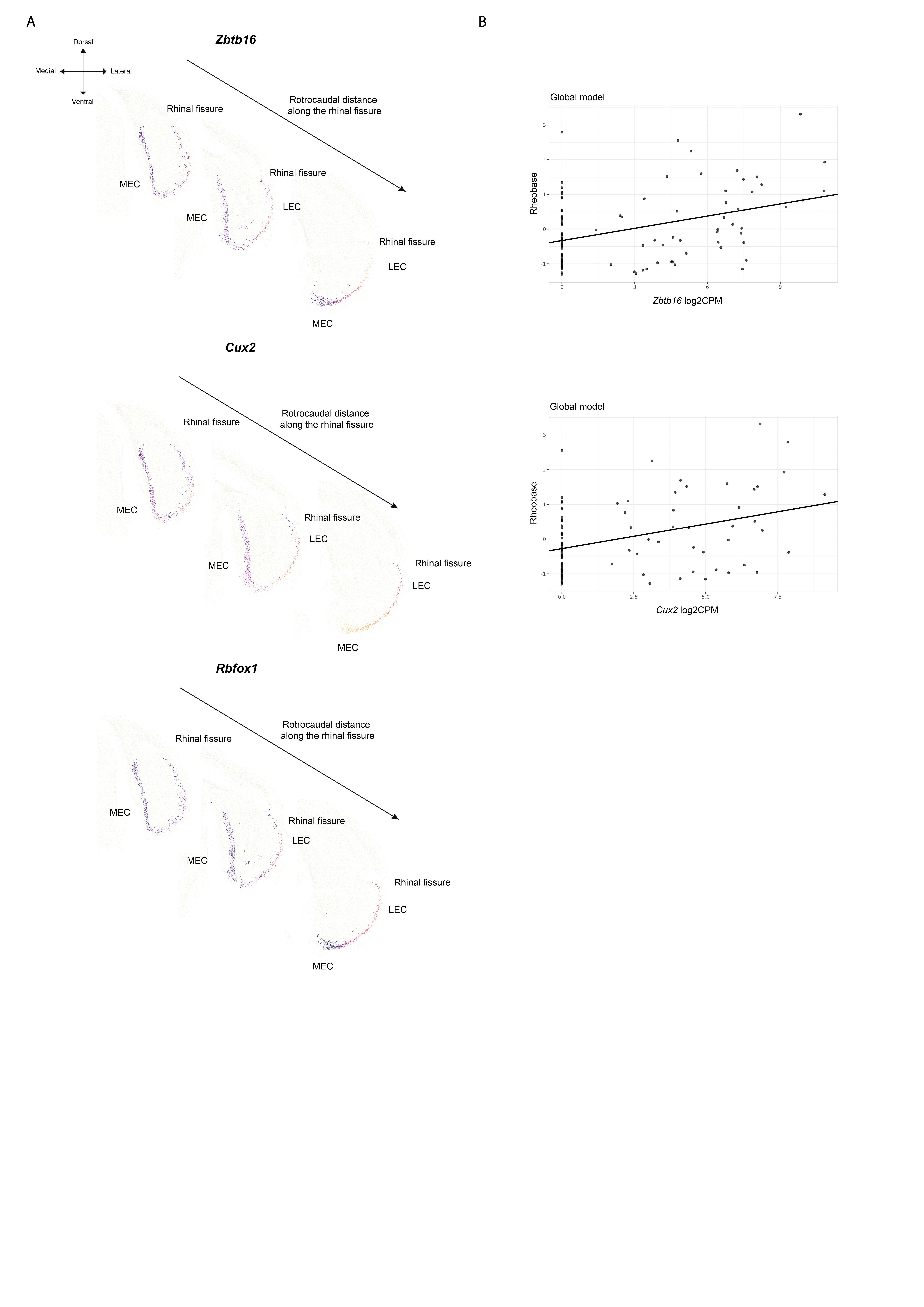
